# A shared metadata commons for federated research software discovery and reuse

**DOI:** 10.64898/2026.12.12.772303

**Authors:** Mihail Anton, Bérénice Batut, Mateo Boudet, Salvador Capella-Gutierrez, Solenne Correard, Saurabh Dome, Maria Doyle, José M. Fernández, Alban Gaignard, Josep Ll. Gelpí, Carole Goble, Björn Grüning, Ove Johan Ragnar Gustafsson, Jennifer Harrow, Alireza Heidari, Hans Ienasescu, Frederick Jaya, Arash Kadkhodaei, Matúš Kalaš, Steven Manos, Ana Mendes, Kota Miura, Steffen Möller, Mitchell O’Brien, Stuart Owen, Magnus Palmblad, Perrine Paul-Gilloteaux, Yasset Perez-Riverol, Dmitry Repchevsky, Claire Rioualen, Olivier Sallou, Veit Schwämmle, Stian Soiland-Reyes, Pavlína Špringerová, Mariia Steeghs-Turchina, Marco Antonio Tangaro, Jonathan Tedds, Federico Zambelli, Oleg Zharkov, Paul Zierep, Hervé Ménager

## Abstract

Research software is fundamental to contemporary science, yet its discovery and reuse are hindered by metadata that are fragmented and inconsistently maintained across registries, packaging systems and execution platforms. The Research Software Ecosystem (RSEc) addresses this challenge by providing an open, centralised, version-controlled metadata commons that aggregates a wide range of sources, while remaining agnostic to specific metadata schemas. By synchronising, validating and cross-linking metadata across services, the RSEc supports software discovery, evaluation, deployment, and reuse, while reducing the curation burden on individual platforms through a coordinated metadata access point for software metadata. Here, we describe the design principles and technical architecture of the RSEc, and illustrate its use through the RSEc Atlas web portal, ecosystem-wide queries over its linked-data graph, and a command-line application that draws on RSEc metadata to help researchers find and deploy computational tools. Connecting existing systems and their metadata is what enables the RSEc to provide a fuller realisation of FAIR (Findable, Accessible, Interoperable and Reusable) research software.

## Introduction

Research software is a core component of contemporary scientific practice. It contributes to data-driven research that ranges from computational experimentation and method development to multi-step data analysis workflows. Irrespective of the application area, such research requires that researchers can find, understand and use suitable software resources that can address their scientific questions. The information that addresses these requirements, referred to as software metadata, can facilitate a wide range of use cases in the research lifecycle [1]. For instance, metadata may be used to enable the discovery of tools in registries, facilitate their deployment through specialised packaging or containerisation systems, or support their execution and benchmarking within automated workflow environments. These metadata should also reflect the complex nature of modern research software, which encompasses source code, compiled objects, packaged software, online services, and wrappers.

A critical challenge for research software is the misalignment between the long-term utility of the software and the short-term nature of research funding cycles, which often end after the initial development phase. In contrast to research projects, scientific software may remain in use for decades. It can outlast individual research projects, funding cycles, and even scientific careers. For example, CLUSTAL [2], BLAST [3], and their successors have been used for over three decades, evolving to accommodate multiple scientific paradigms and technical platforms. Such longevity needs a robust and lightweight infrastructure capable of preserving software descriptions long after the original support has ceased. To sustain continued use, this infrastructure must encompass not only the metadata systems, registries, and catalogues that document software properties, but also platforms that enable benchmarking, deployment and execution of research software.

The metadata underpinning these systems, however, remain fragmented and inconsistent. The formats of these metadata vary considerably across different packaging systems, workflow platforms and benchmarking services – an outcome that results from the specific properties to be captured as well as the technical and functional requirements of each system. Many of these formats have already been described and compared [4], and common properties have also been identified through crosswalks with metadata vocabularies such as CodeMeta [5]. However, these resources, and their associated metadata, are often developed and maintained in isolation. This limits capabilities that could emerge from their integration, including seamless interoperability.

The rapid growth of software tools, driven by technical and scientific advances, is illustrated in Figure 1: new software records continue to accumulate across disciplines (panel A), and software is increasingly reported in research, with mentions in the scientific literature nearly doubling between 2017 and 2020 (panel B). In this expanding landscape, a key use case is that of an end user wanting to select a particular tool from the multitude of available options in order to perform a given task, for example gene set analysis [9]. Such a choice depends on two kinds of metadata: descriptions of what a tool does, which the FAIR principles address through enriching metadata with ontology concepts covering tool topics and functions; and evidence of whether it can be trusted, which initiatives such as the European Virtual Institute for Research Software Excellence (EVERSE) address through software quality indicators and tools to evaluate them [10]. As the number of tools grows, curating and updating both kinds of metadata becomes increasingly demanding [11], a curation load illustrated in Figure 2 through the delay between the publication of software and its registration in bio.tools. Therefore, without coordinated mechanisms to aggregate and align metadata across services, the growth of research software risks outpacing the capacity to effectively discover, understand, and reuse it.

**Figure 1:**
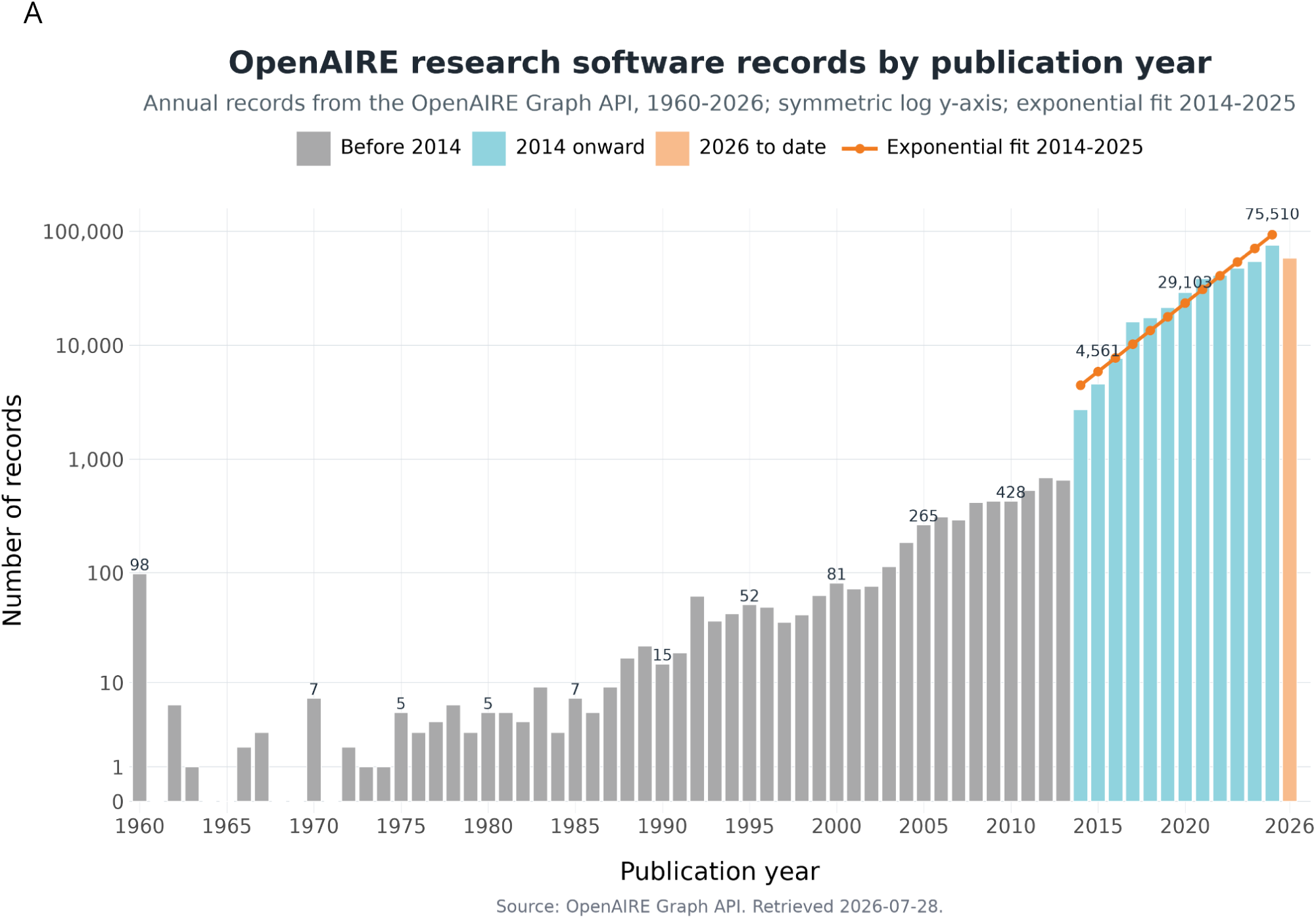
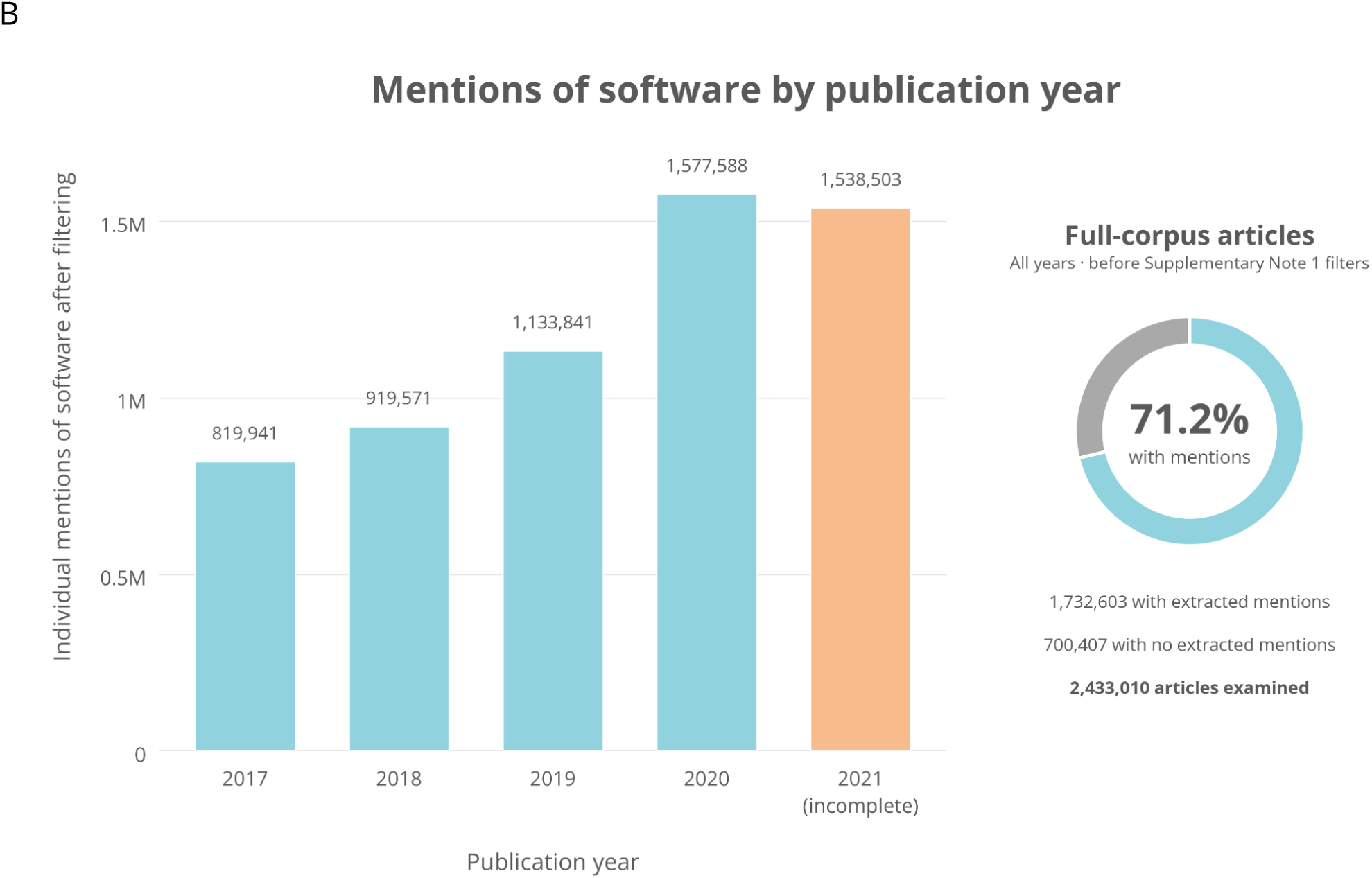
(A) Number of new records classified as software in the OpenAIRE Graph Dataset [6] per year, across all scientific fields. Annual counts have increased for more than 50 years, with approximately exponential growth over the last decade. Counts are non-cumulative and shown on a logarithmic scale. (B) Mentions of software by publication year (2017–2021, CZ Software Mentions [7], [8]). Bars show individual mentions retained after the initial entity and non-software filters for 2017–2021 in Supplementary Note 1. Each retained mention counts separately, including repeated mentions within the same article. The 2021 count is incomplete because corpus collection ended in October 2021. The donut summarises articles in the full original corpus, across all years and before filtering in Supplementary Note 1: 1,732,603 articles (71.2%) had at least one extracted mention, and 700,407 (28.8%) had none, out of 2,433,010 examined articles. The bars and donut therefore describe different units and time spans. Annual counts precede journal scoping and sampling.

**Figure 2.**
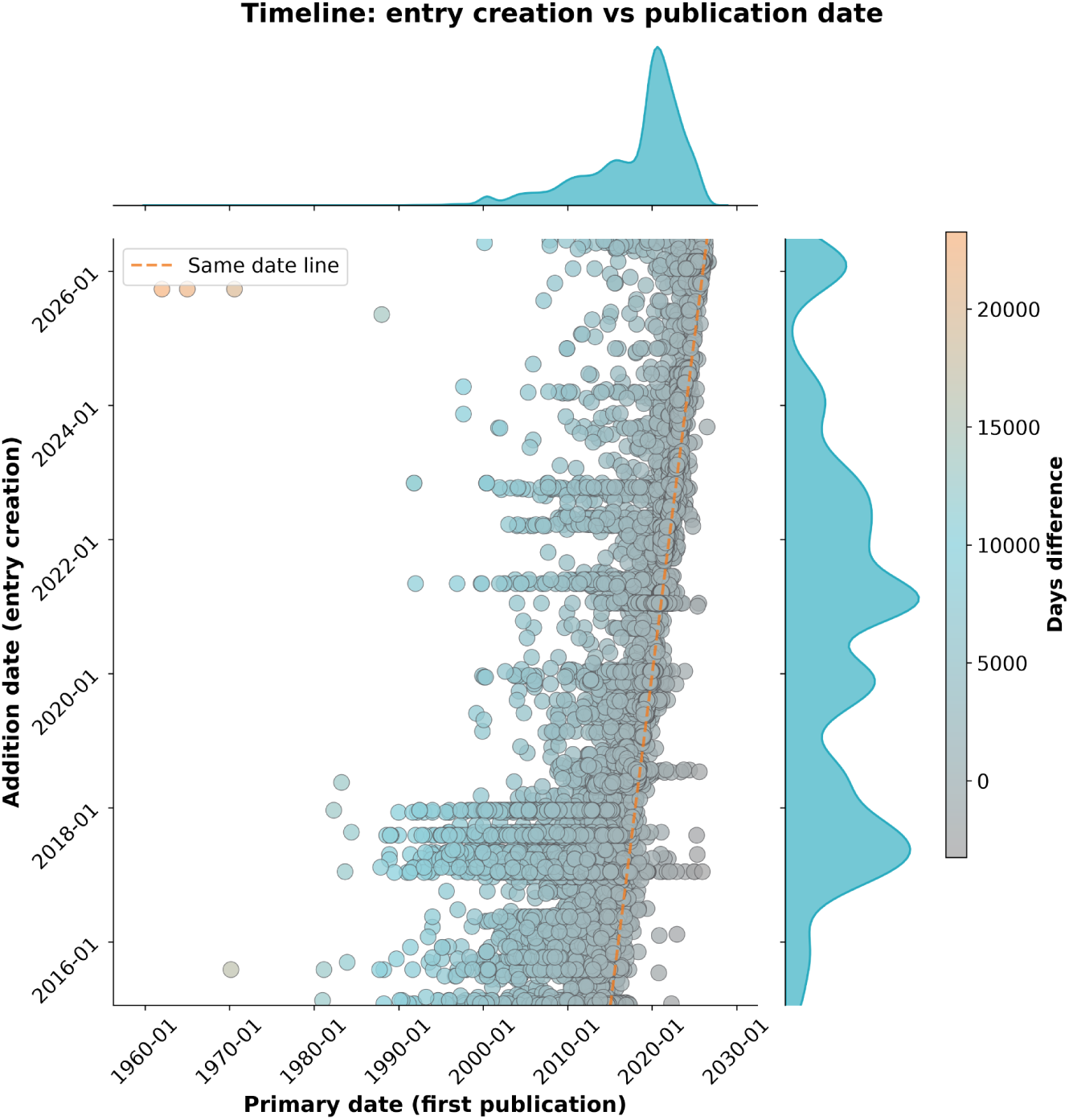
New entries in bio.tools, the software registry for life sciences, plotted by year of their addition versus the year of earliest publication. The analysis excludes 4,977 entries without an associated publication date from the dataset containing 34,233 entries spanning between 1962 and 2026.

Here, we introduce the Research Software Ecosystem (RSEc), an open metadata commons established within ELIXIR, an intergovernmental organisation that coordinates life science resources across Europe [12]. Its members have developed and maintained open resources to assist scientists in finding, understanding and accessing life sciences tools, with contributions from European initiatives, including the European Open Science Cloud (EOSC). The purpose of the RSEc is to maintain and preserve high-quality metadata for research software, integrating software metadata from many resources and any scientific domain. As a software metadata lake, it centralises, shares and synchronises metadata continuously across registries, packaging systems and execution platforms. The resources integrated to date are the WorkflowHub (https://workflowhub.eu) [13] (∼1,600 workflows) and bio.tools (https://bio.tools) [14] (∼34,500 entries) registries; the OpenEBench (https://openebench.bsc.es) benchmarking and monitoring platform [15] (∼40,000 entries); the BioContainers (https://biocontainers.pro) container-based deployment infrastructure [16] (∼9,000 tools); the Galaxy (https://galaxyproject.org) platform [17] (∼10,000 tools from ∼1,800 suites); the Bioconda (https://bioconda.github.io) [18] (∼11,100 recipes), Bioconductor (https://bioconductor.org) [19] (∼2,400 R packages) and Debian (https://www.debian.org) [20] (∼1,500 packages) packaging systems; and the BIII.eu (https://biii.eu) portal [21] (∼1,450 image analysis tools). These numbers, current as of October 2026, are indicative of scale only: the resources describe different kinds of entities (workflows, tools, container images, package recipes); therefore, their counts are not directly comparable. The software descriptions link research software across these interoperating resources, making tools more findable and accessible through connected metadata and common ontologies. Among these ontologies, the EDAM ontology [22] provides a semantic layer shared across many of the services to describe the scientific purpose of the software through a common, machine-readable vocabulary.

By connecting these resources, the RSEc places tools in a richer context of provenance, benchmarking, packaging and usage than any single record could provide, thereby bringing software closer to the FAIR principles. Although initiated in life sciences, its design addresses a general problem: how to align research software metadata across independently governed services without replacing them. To this end, the RSEc pursues three objectives: (i) to synchronise metadata from major software-related services while preserving each source’s records in their native format; (ii) to cross-link these records into a single, versioned entry per software tool; and (iii) to derive harmonised views from these entries, illustrated below through a web portal and a linked-data graph, for downstream services and users.

## Results

The RSEc aggregates metadata from widely used services that support software discovery, deployment, execution and benchmarking (Figure 3). It centralises and organises high-quality metadata for scientific software, thereby providing a single access point to versioned and traceable software metadata. By synchronising metadata from different sources, the ecosystem serves two groups of stakeholders. First, metadata providers record, maintain and expose structured information about research software. Second, metadata consumers use this curated information to underpin software discovery, evaluation, and deployment, as well as reproducible analyses. The following subsections describe the benefits that the RSEc approach brings to these distinct stakeholders.

**Figure 3.**
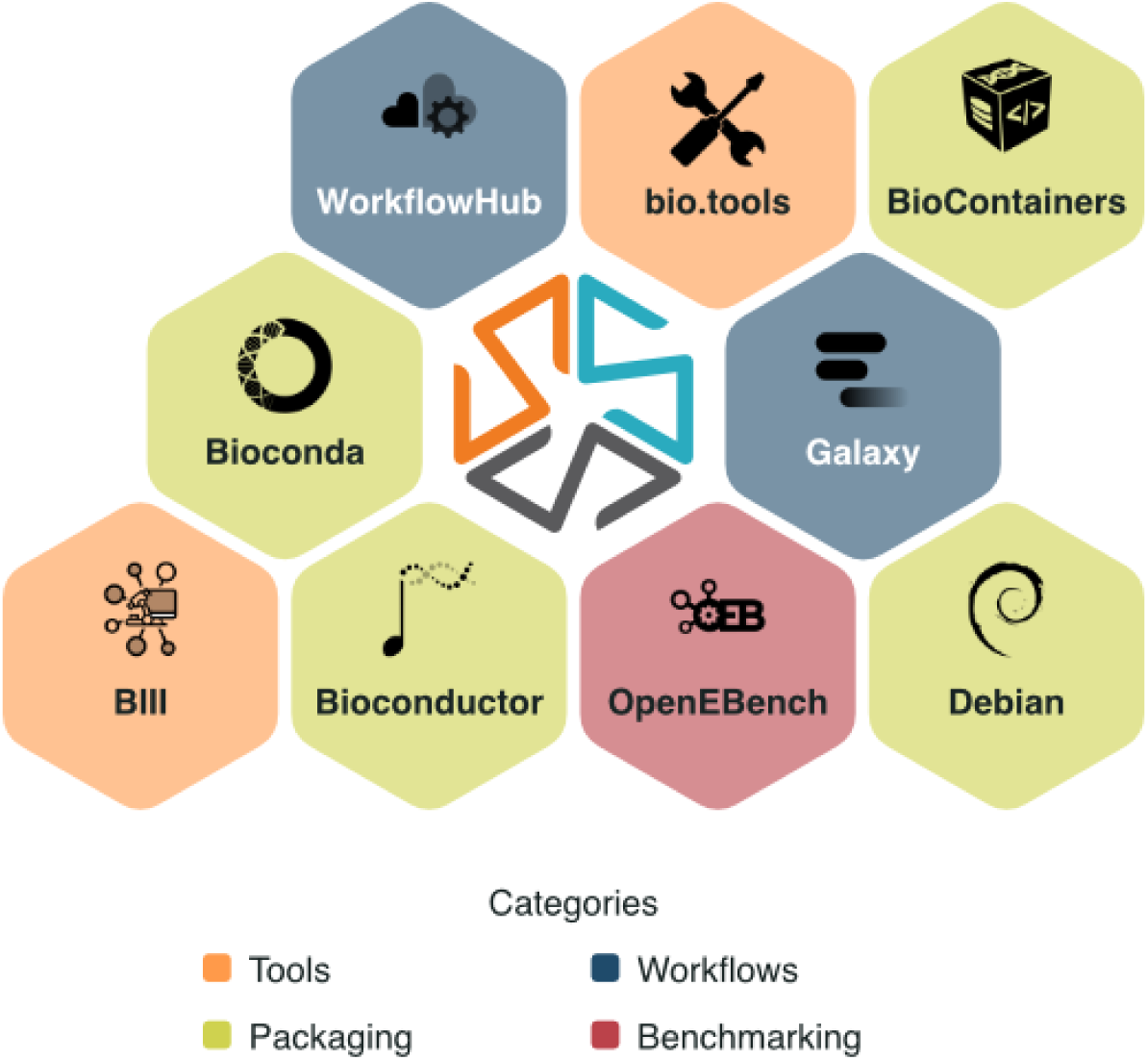
Metadata sources integrated into the RSEc. The RSEc (centre) ingests metadata from nine services, coloured by the type of metadata they contribute: tool registries (bio.tools, BIII), workflow platforms (WorkflowHub, Galaxy), packaging and distribution systems (Bioconda, BioContainers, Bioconductor, Debian) and benchmarking (OpenEBench). Details of each integration are given in Methods.

### A versioned metadata commons

The RSEc uses a federated strategy. It provides a shared metadata backbone, enabling interoperability between otherwise independent services rather than replacing individual registries or packaging systems. Transparent, version-controlled alignment and cross-linking reduce the duplication of curation effort, provide a versioned history of software metadata and improve consistency across platforms by resolving metadata. The core of the RSEc is a public Git repository with automated synchronisation pipelines housing metadata for over 43,000 software tools using a file tree of structured plaintext files (JSON, YAML, JSON-LD and Turtle).

Materialising the metadata in a single repository, rather than querying each service on demand, is a deliberate choice. Pairwise synchronisation between *n* services requires on the order of *n²* links, each maintained by two parties, whereas a shared commons requires one per service; queries that span sources – for example, which tools have a container image, a Galaxy wrapper and a benchmarking record – require the records to be aggregated before they can be joined, and would otherwise depend on the availability and rate limits of every upstream interface at query time. Keeping the aggregated records under version control additionally retains the raw, source-native history of every change, so that any past state of the commons can be reconstructed and cited. The commons thereby functions as a ready-to-consume software metadata service: a single, versioned access point that can be adopted not only by the services synchronised within the ecosystem, but by any external system, as Shelley illustrates below.

This federated approach facilitates the integration of metadata from various sources and communities. Because integration does not impose an overarching metadata format, the RSEc accommodates diverse metadata representations from all stages of the software lifecycle. It thereby decouples metadata creation from integration, centrally accommodating the evolving landscape of software metadata schemas while ensuring compatibility with existing specific metadata standards.

The benefit of integrating multiple sources is visible in the coverage of the software named in the literature: in a sample of life-science publications from 2017–2021 (CZ Software Mentions [8]), bio.tools alone describes 62.9% of software mentions, rising to 67.8% when all RSEc sources are combined; by distinct software entity the corresponding figures are 49.1% and 57.6% (Figure 4A; Supplementary Note 1). Aggregation also increases the completeness of the metadata record itself. For tools described by two or more RSEc sources, the union of all sources carries the properties mapped to each FAIR Principles for Research Software (FAIR4RS) [11] principle for a larger share of tools than any single source does, with the largest gains for rich metadata, version identifiers and retrieval by identifier, and the smallest for access conditions and data exchange, where the property is sparse in every source (Figure 4B; Supplementary Note 2).

**Figure 4.**
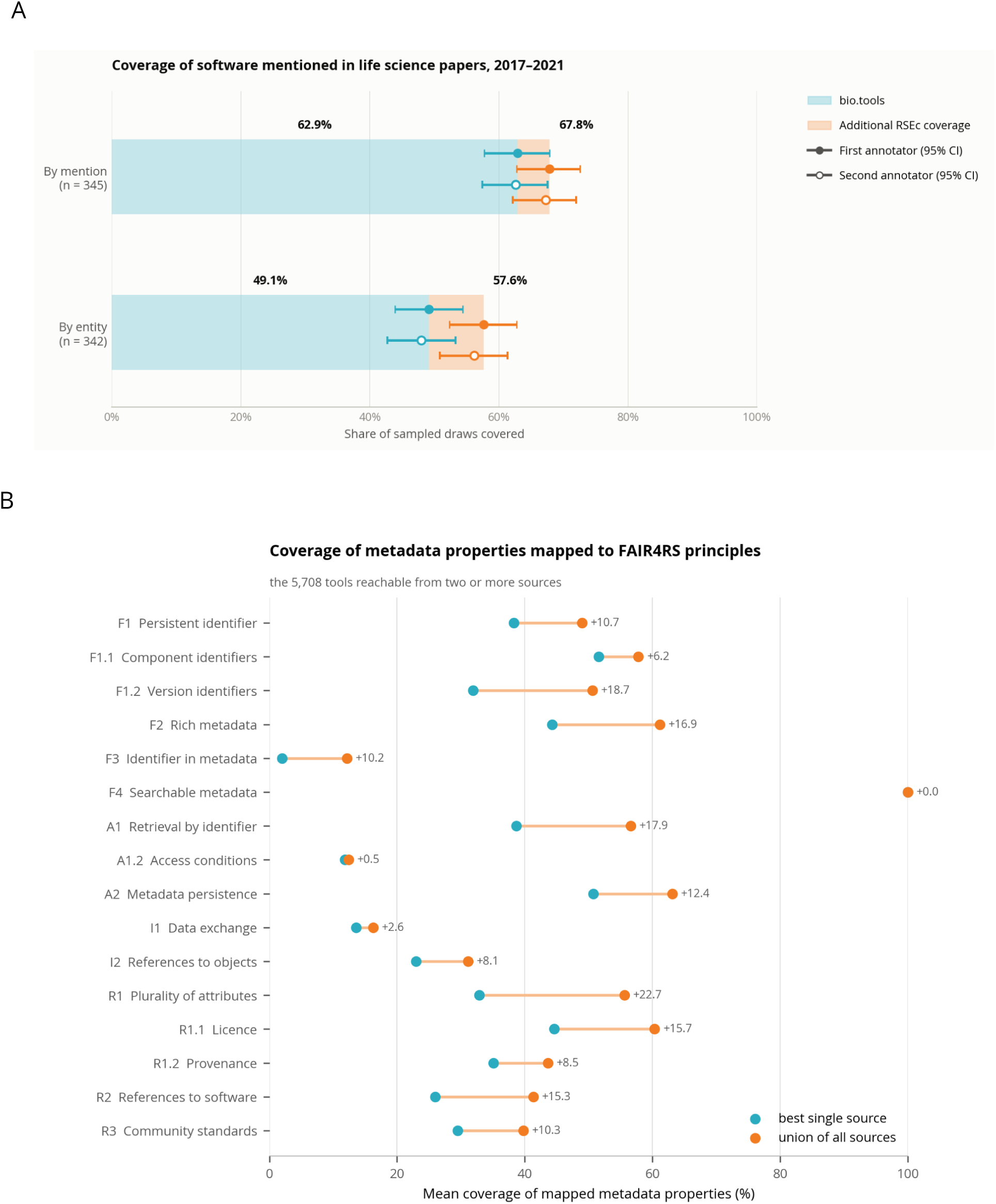
(A) Coverage of software mentioned in life-science articles (2017–2021, CZ Software Mentions) by bio.tools alone and by the RSEc. Coverage is estimated by mention (n = 345) and by a distinct software entity (n = 342). Mentions were matched to registry records by one author (HM, first annotator); as a sensitivity check, 100 ambiguous items were re-assessed by a large language model without access to the original decisions (second annotator). Bars and their labels show the first annotator’s estimates, which are the values reported in the text; cyan is bio.tools coverage and orange the additional coverage from other RSEc sources. Points with 95% Wilson intervals show each annotator’s estimate for bio.tools (cyan) and the RSEc (orange); filled markers are the first annotator, hollow markers the second. Intervals apply to individual estimates, not to their mean or to the additional coverage. WorkflowHub, Galaxy workflows and OpenEBench metrics are excluded from the RSEc index in this analysis. Methods, models and prompts are given in Supplementary Note 1. (B) Aggregation gain by FAIR Principles for Research Software (FAIR4RS) principle [11] for the 5,708 tools described by two or more RSEc sources (13.3% of 43,031), including records connected through validated cross-references. For each principle, the value is the mean, across tools, of the share of mapped metadata properties present. Cyan markers show the best single source per tool, selected by the total number of properties present; orange markers show the union of all sources. Row labels give the gain in percentage points. F4 is satisfied by all sources by construction, so its gain is zero. Properties are assessed by presence, not by the quality of the values, and OpenEBench is excluded as a supplier. The property mapping and per-source breakdown are given in Supplementary Note 2.

For benchmarking studies, developers can query the metadata commons using explicit selection criteria to identify potentially equivalent tools, complementing manual literature searches and supporting reproducible tool selection [23]. Furthermore, the RSEc repository provides a unified way to obtain usage metrics that allow developers to assess their software’s impact and integration across various platforms, including Galaxy servers and WorkflowHub.

The RSEc repository regularly synchronises metadata with its authoritative sources and retains a versioned history of changes, so that any past state of a record can be recovered. This supports not only software use but also reproducibility, provenance tracking and citation, and gives curators an audit trail of how each record has evolved. Curators also benefit from increasingly automated maintenance. For example, a bidirectional bridge between GitHub and bio.tools [24] synchronises metadata in both directions: annotations curated in bio.tools are propagated to the corresponding GitHub repositories, and information maintained in those repositories is reflected in bio.tools entries. Such automation reduces the manual effort needed to keep software metadata up to date, allowing curators to focus on data quality and completeness.

The RSEc metadata commons applies quality control at several points in the metadata lifecycle. Continuous integration (CI) workflows retrieve metadata from upstream sources, validate source-specific files, generate reports on repository contents and export downstream formats. For deeper integrations, records may also be transformed between schemas, checked against protected fields or synchronised back to an upstream service after validation. These checks support reproducibility because each update is associated with a repository history, an automated workflow and a specific source.

Validation and cross-resource linking in the RSEc are source-specific. Selected JSON and YAML files are checked syntactically, whereas semantic validation is delegated to bio.tools. Cross-resource linking relies on explicit identifiers supplied in source metadata, for example between Galaxy tools and bio.tools entries. For Bioconductor packages, candidate matches with bio.tools entries can additionally be identified using configurable criteria, including names, homepages and publication DOIs. Such associations do not independently establish that two records describe equivalent software. Ambiguous mappings, for example where a tool is described individually in one resource and as part of a suite in another, require expert review.

Governance and sustainability are essential considerations for any shared metadata commons. The community-driven governance structure of the RSEc includes an operational committee, where participating services are represented, and a strategic committee that guides priorities (https://research-software-ecosystem.org/governance). The RSEc follows open development practices: curation responsibilities are distributed across contributing communities, and automated validation workflows support quality control. Long-term sustainability is pursued through integration with established research infrastructures and by minimising duplication of effort across participating services.

### RSEc Atlas

The RSEc Atlas (https://atlas.research-software-ecosystem.org) [25] is a demonstrator web application that uses tool-centred views to support the exploration of the aggregated research software metadata in RSEc. Implemented as a static site hosted on GitHub Pages, it acts as a unifying portal that presents information from different metadata providers into a single, cohesive view for each RSEc entry, including links to related workflows and training materials where available. The Atlas selectively merges the metadata in the RSEc, focusing on information that directly supports usability, and presents this information in an interactive user interface (Figure 5).

**Figure 5.**
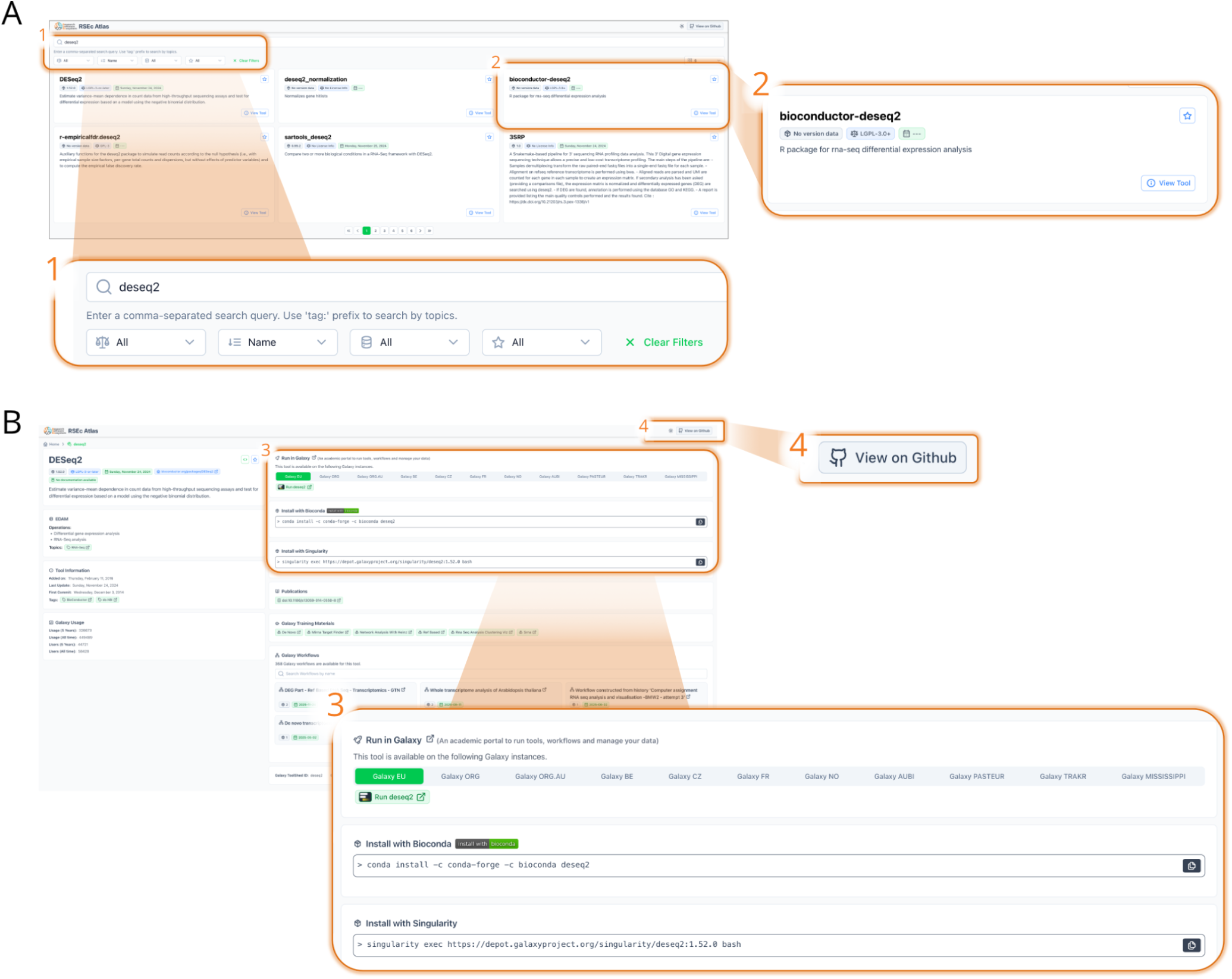
RSEc Atlas web interface. A. The RSEc Atlas homepage, where users can search, filter, and browse through a large collection of tools and containers (box 1). Each tool page displays key metadata, badges, and a quick link to view detailed information (box 2). Pagination and advanced search options are available for efficient navigation. B. An individual tool page, in this case for DESeq2, where users are immediately presented with different ways of interacting with the tool, either in Galaxy, by installing it from Bioconda, or by using a container (box 3). On the left side, a short description of the tool is provided, as are corresponding EDAM concepts, key dates and Galaxy usage statistics. Training materials are also shown on the page, together with a paginated view of related workflows. Clicking the *View on GitHub* button in the upper right corner (box 4) redirects the user to the source location of the metadata of the tool displayed on the page.

Users can search across tool names, descriptions, and tags, including EDAM topics and bio.tools collections. They can narrow results based on data availability: for example, whether a tool is available in Galaxy or Bioconda, its software licence, or user-defined favourites. Users can also access Bioconda installation commands, Singularity execution commands, and direct links to launch tools on multiple Galaxy instances. Other key features include the ability to view scientific operations via EDAM, publication references, Galaxy usage statistics and links to relevant training materials or workflows. Search queries are preserved in shareable hyperlinks.

The Atlas primarily serves three groups of human users: researchers looking for information about a tool, developers looking to improve the visibility of their tool and associated resources, and curators who would like to propose edits. For developers, the Atlas offers advantages throughout the research software lifecycle. Most immediately, developers gain enhanced visibility, as their software becomes more discoverable and accessible to potential users, thereby increasing adoption likelihood. The Atlas also simplifies maintenance by enabling developers to update and manage their software metadata as it is directly linked from the corresponding tool page (Figure 5B).

The Atlas is the human-facing interface to the RSEc. Machine consumers, e.g., AI agents, indexing services, and downstream applications such as Shelley, can use directly the GitHub repository, in raw or linked data form, which exposes the same metadata in machine-actionable form.

### Linked data enable ecosystem-wide queries

Rather than maintaining a database of isolated records, the RSEc represents its aggregated metadata set as linked data. This choice follows directly from the federated design: the commons must combine records from independently governed sources without imposing a single schema on them, and linked data addresses exactly this problem. Each statement remains attributable to its source, records describing the same tool are connected explicitly through shared identifiers rather than merged irreversibly, and the result is more semantically interoperable than a bespoke API would be. By using persistent identifiers (PIDs) and standardised serialisations, including JSON-LD and RDF Turtle [26], the RSEc transforms flat metadata into a machine-actionable graph that links software tools to their authors, funding sources, and ontologies across platforms, so that the metadata remains interoperable regardless of its origin. This is a direct implementation of the FAIR interoperability principles, which call for formal knowledge representation, shared vocabularies, and qualified references between metadata. The dataset uses the established Schema.org data model [27] whose markup is harvested by the generic web agents, together with Bioschemas [28], a community-driven, domain-specific extension which includes the ComputationalTool (https://bioschemas.org/profiles/ComputationalTool) and ComputationalWorkflow (https://bioschemas.org/profiles/ComputationalWorkflow) profiles.

The linked data representation is automatically maintained through CI workflows that synchronise the upstream metadata sources. This keeps it aligned with current ontologies and the most recent software releases and metadata updates, while minimising manual curation and preserving consistency between the authoritative repository and its semantic representations.

Overall, the linked data representation provides a standardised and expressive semantic framework for describing aspects such as software functionality, technical requirements, and licensing, while remaining compatible with widely adopted web standards. The serialisations used facilitate ingestion by semantic web infrastructures such as SPARQL endpoints and support indexing by search engines and other automated agents, thereby improving discoverability and reusability across heterogeneous applications. To demonstrate this, a SPARQL web interface (https://research-software-ecosystem.org/sparql) powered by Oxigraph [29] was built to allow metadata queries using the SPARQL standard. Examples of queries are presented below as Queries 1 and 2, with corresponding results shown in Tables 1 and 2.

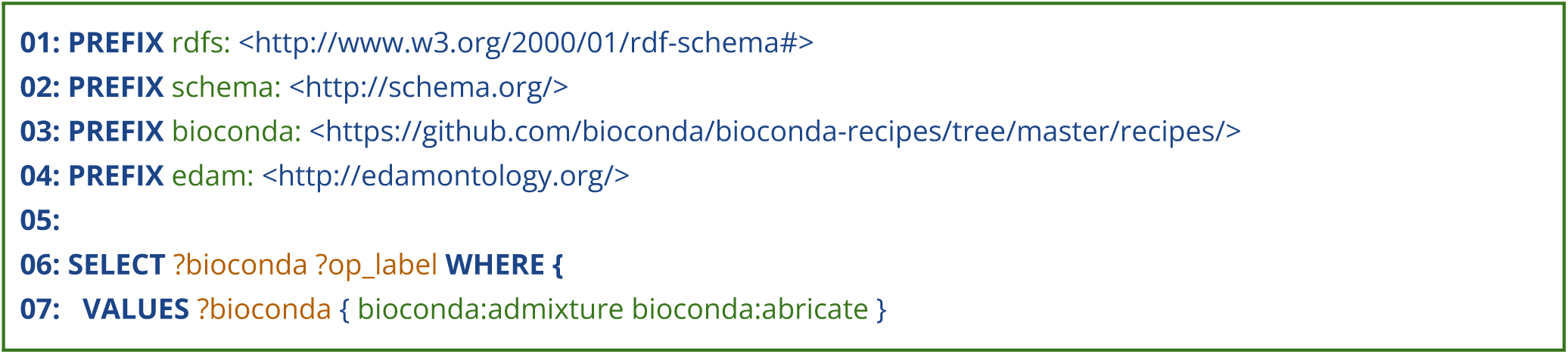
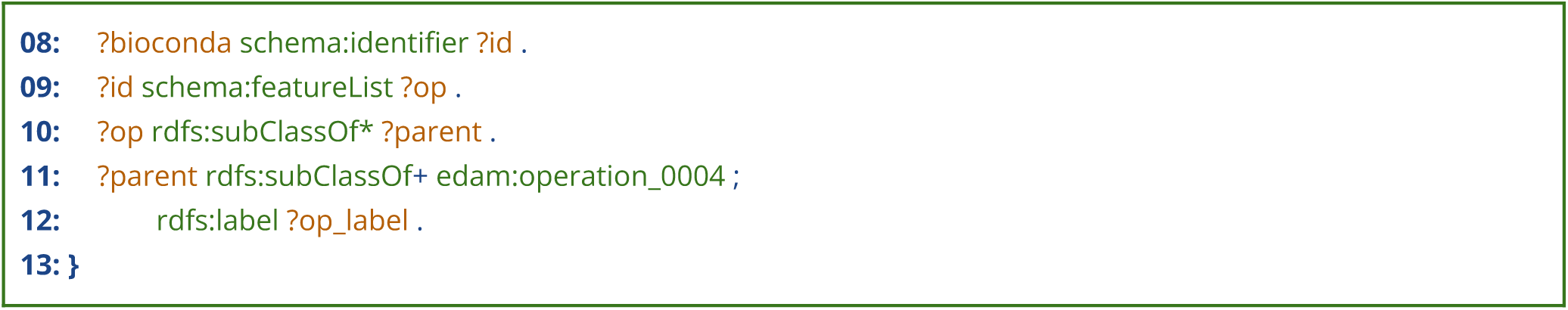

**Query 1.** This SPARQL query shows how the RSEc linked data helps in semantically cross-linking software and packages. Here, for two Bioconda packages, we dynamically extract the EDAM annotations describing what the tools do (line 9) from the bio.tools entry (line 8), and we also collect all inherited annotations from the EDAM ontology itself (line 11, rdfs:subClassOf* SPARQL property path)

**Table 1.**
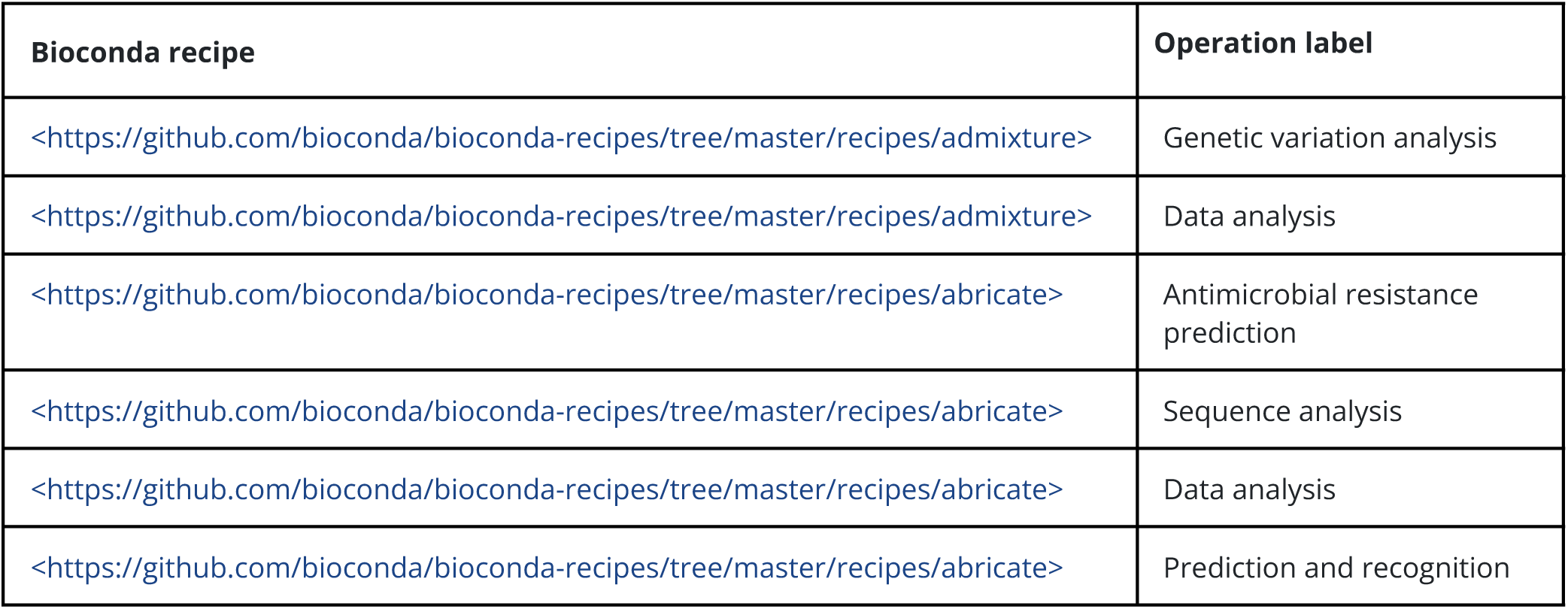
Results of Query 1: the 6 EDAM operations performed by the Bioconda packages “admixture” and “abricate”.

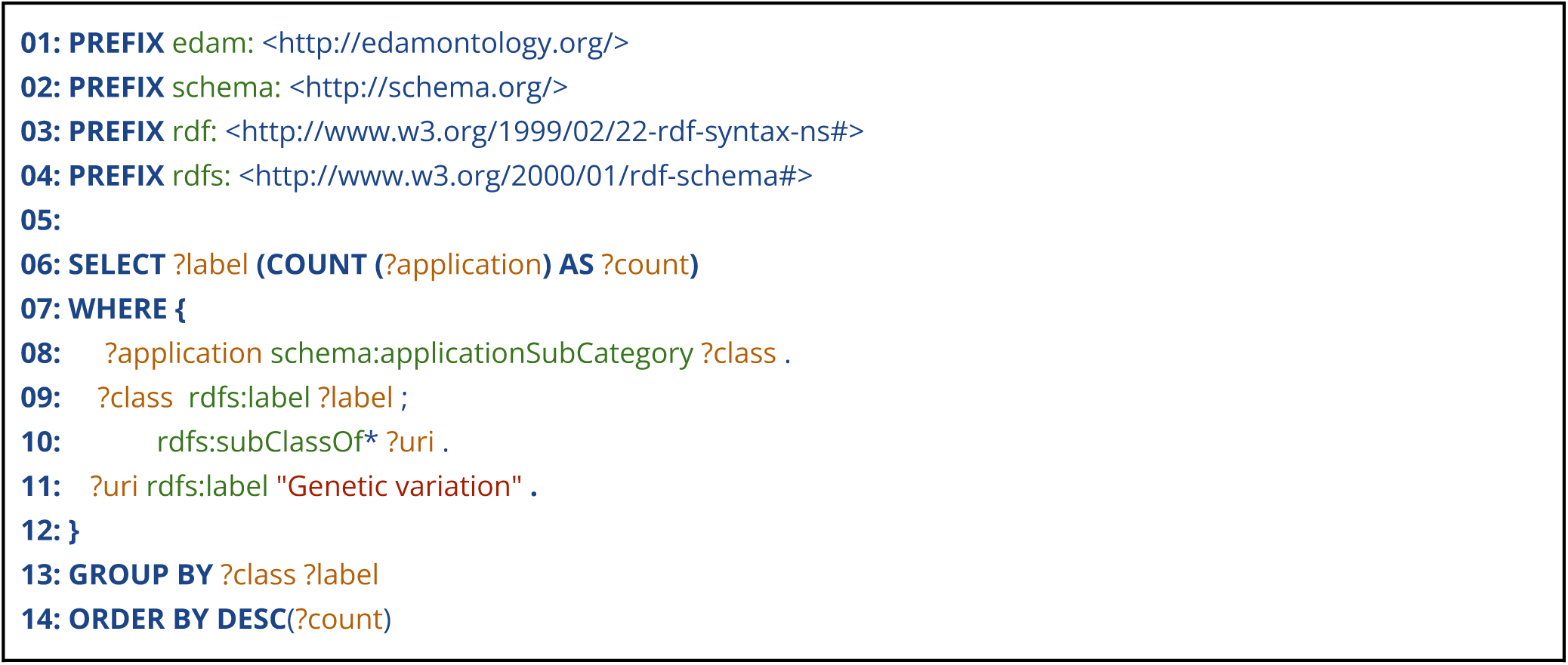

**Query 2.** This SPARQL query counts recursively the number of entries annotated with the given EDAM topic “Genetic variation” (line 11) and all of its subtopics by traversing the EDAM hierarchy (line 10, rdfs:subClassOf* property). Results are ordered by decreasing count.

**Table 2.** Result from Query 2: number of tools annotated with the topic “Genetic variation” or with its subtopics “DNA polymorphism”, “DNA mutation”, “Structural variation” and the subtopic of the latter, “Copy number variation”, as retrieved 26 October 2026.

| **EDAM topic** | **Number of entries** |
|---|---|
| Genetic variation | 1706 |
| DNA polymorphism | 1326 |
| Structural variation | 253 |
| DNA mutation | 101 |
| Copy number variation | 74 |

Since these metadata are expressed as linked data, they are machine-readable and can be consumed directly by FAIR assessment tools. Using FAIR-Checker [30], each representation of the *Abyss* bioinformatics tool was scored against the individual FAIR sub-principles [31], yielding a global score per source. The bio.tools metadata ranked most FAIR (87.5%), ahead of Debian (83.3%), Bioconda and BioContainers (75.0%), and Galaxy (66.7%). The per-metric breakdown explains these gaps: all sources are penalised on F2A and I1 (missing DCTerms/DCAT terms), bio.tools alone provides provenance (R1.2), Bioconda and BioContainers additionally fail I3 (which rewards metadata linking out to at least three distinct external authorities, e.g. cross-references to other registries or resolvable identifiers), and Galaxy scores lowest through combined losses on access rights (A1.2), license (R1.1), and provenance (R1.2). More details on these evaluations are available in Supplementary Note 3.

The SPARQL endpoint gives full access to the knowledge graph, but writing queries requires technical expertise: understanding the structure of the EDAM ontology and the data (Schema.org and Bioschemas), as well as knowledge of the query language. This puts the graph out of reach for many researchers and workflow designers. To lower this barrier, we developed an additional layer that makes the knowledge graph accessible to large language model (LLM) agents through a Model Context Protocol (MCP, https://modelcontextprotocol.io) server. It consists of a small set of read-only API endpoints (also called MCP tools) that wrap predefined SPARQL queries. AI assistants can use them to find EDAM concepts, list the software annotated with those concepts, and retrieve a tool’s license, inputs and outputs, or full metadata. For researchers, this means asking in plain language ("which tools align sequences, and which formats do they read?") and getting answers from the graph, with no query to write. For machines, each tool takes validated arguments and returns structured JSON, so AI agents can chain calls reliably without sending arbitrary queries or altering the data. Every answer is computed from the graph at call time, not generated from the model’s memory. It can be traced back to the original annotations. In addition, missing information, such as a tool without input/output annotations, is reported as missing. This brings another benefit: agents can use these reports to spot gaps in the annotations and point curators to the entries that need attention.

### Shelley: A bioinformatics tool finder and module builder for containers on BioShell

BioShell (https://bioshell.org.au) is an Australian national bioinformatics research environment and service developed by the Australian BioCommons and the Sydney Informatics Hub, that aims to make command-line bioinformatics more accessible to life scientists. BioShell mounts the Galaxy Project’s CernVM File System (CVMFS), giving users on-demand access to more than 13,000 tools and 118,000 versioned BioContainer images. However, these images are identifiable only by name, version and build string, with no description of what each tool does, making the collection difficult to navigate, especially for novice users. BioShell’s command-line assistant, Shelley (https://github.com/Sydney-Informatics-Hub/shelley) [32], addresses this by matching available containers to RSEc records, integrating RSEc metadata directly into software discovery. For each tool, Shelley exposes its description, homepage, and EDAM annotations of functions, inputs, and outputs, and suggests similar entries when no exact match exists (Figure 6). BioShell demonstrates how RSEc metadata can be operationalised at scale to make large software collections more discoverable and accessible to researchers.

**Figure 6.**
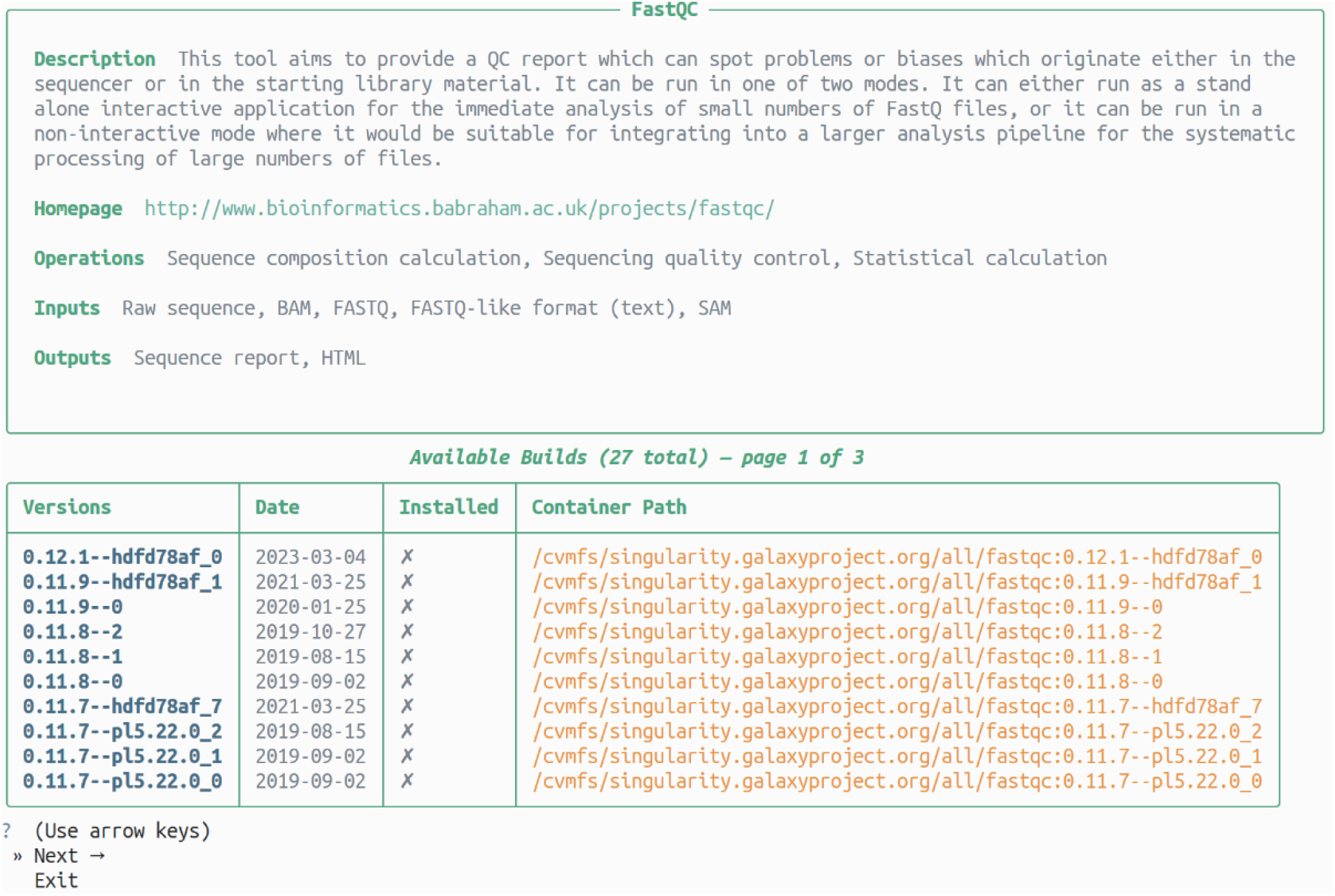
Output of ‘shelley find fastqc -v’ on BioShell. The upper panel shows metadata from the FastQC bio.tools record as synchronised into RSEc: its description, homepage, and EDAM operations, inputs and outputs. The lower table lists every FastQC container build in the Galaxy Project’s CVMFS repository, with its build date, installation status and full container path.

Using the RSEc as its default search corpus lets Shelley benefit from the breadth and richness of the RSEc’s metadata, including tool descriptions and EDAM annotations. The same properties enable more than keyword matching. Consistent EDAM annotations provide a controlled vocabulary into which natural-language queries can be reformulated, and the citation and usage metrics inherited from bio.tools supply input for ranking search results. Finally, because Shelley consumes the commons directly, any source added to the RSEc enriches the corpus of software and metadata searchable through Shelley without any change to the tool itself.

## Discussion

Previous efforts, including BioSWR [33], FAIRsoft [34], BioCatalogue [35] and EarthCube’s Software Functions Ontology [36] have explored semantic annotation, FAIR-aligned metadata practices, and service cataloguing. Together, these initiatives address different stages of the research software lifecycle, further underscoring the need for federated metadata approaches that can align and interconnect their respective contributions.

Beyond domain-specific registries, the Research Software Directory (https://research-software-directory.org) [37], used by several research institutions, provides curated, organisation-centred pages showcasing research software and its impact. The RSEc is complementary: rather than hosting new records, it aggregates and cross-links those maintained by existing community registries.

The distinction between metadata federation and metadata integration reflects two complementary aspects of research software infrastructure. Federation refers to the alignment and synchronisation of heterogeneous upstream metadata sources while preserving their native schemas and community governance models. Integration, by contrast, gives downstream services, such as catalogues, discovery portals and workflow environments, a trusted foundation of harmonised and interoperable metadata views.

In both cases, the objective is not to replace authoritative community registries or code-hosting platforms, but to rely on them as primary sources of truth while enabling cross-resource interoperability – federation through integration. Like the catalogue-oriented architectures developed in the LUMEN project [38], the RSEc explicitly separates upstream metadata alignment from downstream software catalogue construction, thereby enhancing its scalability and sustainability.

Federation through integration has limitations: the RSEc depends on the quality, availability, and stability of upstream metadata, and as such equivalence mapping between tools cannot be fully automated. Addressing these ongoing challenges will require continued community engagement and incremental refinement of curation practices. Furthermore, future work will focus on improving the coverage beyond life sciences, for example via collaborations with nfdi.software (https://nfdi.software), strengthening CI workflows, and further supporting the recognition of software and curation contributions. Recent natural language processing approaches that identify tool mentions across scientific text and workflow code [39] suggest a route to automating candidate generation for such equivalence mappings, and conversely depend on the quality of cross-linked identifier sets such as the RSEc’s to ground their results.

Several metadata standards have been proposed to support software discovery, citation, and reuse, including Schema.org and Bioschemas profiles, biotoolsSchema, CodeMeta, and the Citation File Format (CFF) [40]. While these standards address overlapping concerns, they differ in scope, granularity, and intended use. The RSEc does not mandate the adoption of a single standard; instead, it accommodates multiple schemas and supports crosswalks between them, allowing communities to retain established practices while enabling integration at the ecosystem level. The RSEc is therefore neither a new registry nor a new metadata standard.

As noted above, the specialised needs of the metadata providers have led to the development of a number of data models and formats to store and distribute software metadata. The RSEc aims to integrate as many of these metadata sources as possible. Its format-agnostic strategy facilitates the rapid inclusion of new services and metadata sources, as it does not require the immediate mapping of all source formats to a single, global data model, instead allowing metadata to be stored in its native format. This schema-agnostic strategy supports semantic sustainability by allowing metadata standards to evolve without requiring wholesale migration of existing source records. Deeper interoperability nevertheless requires mappings for a limited set of core elements, particularly software identifiers. Establishing equivalence between records remains difficult because repositories may represent the same software at different levels of granularity. For example, an individual package (e.g., bedtools) is represented as one entry in one resource (bio.tools) and as a full suite of its various functions in another (in Galaxy, 37 distinct tools). Such mappings therefore combine automated candidate generation with expert review. Most critical among these mappings are software identifiers as registered by each individual resource, which are necessary to resolve the identification challenges inherent in a federated and diverse software ecosystem. In some cases, tools are represented individually within one registry but only as part of a broader software suite or toolbox in another, for example BWA (https://bio.tools/bwa), RSAT (https://bio.tools/rsat) and Bedtools (https://bio.tools/bedtools). Establishing equivalence annotations between entries from different tool repositories is a challenging curation task that cannot be performed automatically.

Taken together, these considerations position the RSEc not as a finished resource but as shared infrastructure that develops with the communities it connects. Its coverage grows as further sources are integrated and its utility increases as services build on its harmonised views rather than assembling software metadata independently. Federation through integration thus offers a practical route towards research software metadata that remain findable, interoperable and maintained over the long term, within the life sciences and beyond.

## Methods

The technical architecture of the RSEc comprises a central Git repository that stores software metadata, complemented by a second repository containing CI workflows, which together ensure full provenance and reproducibility. These workflows perform bulk import of metadata from external resources, automated validation, basic reporting on repository contents, and export into additional formats to facilitate downstream reuse. Programmatic access through the GitHub API allows external services to push updates in real time. The RSEc implementation separates the versioned metadata commons from the software that maintains it (Figure 7).

**Figure 7.**
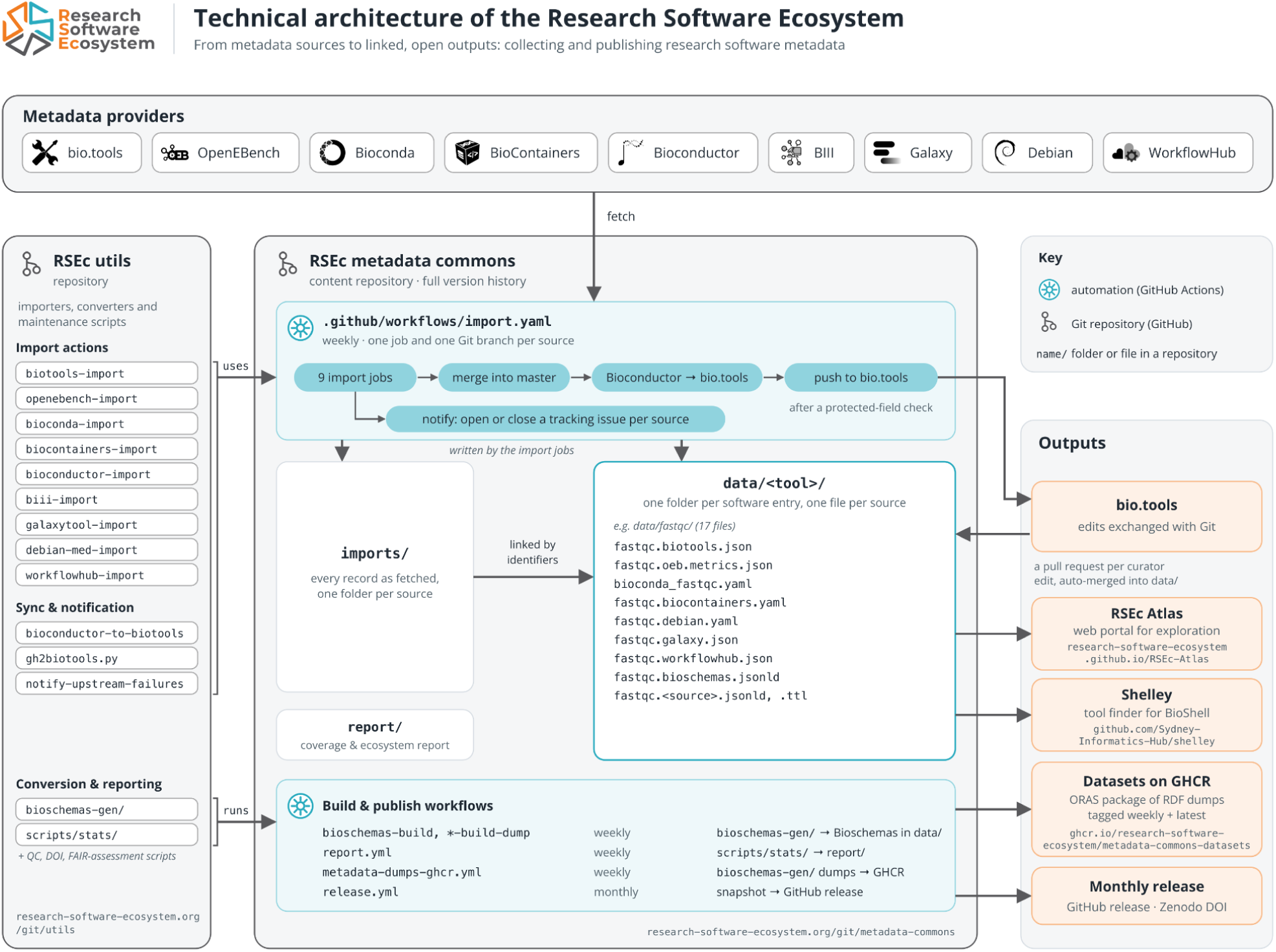
Technical architecture of the Research Software Ecosystem.

EDAM provides concepts for semantic annotation through four sections: *Topic* describes scientific domains and technologies; *Operation* describes computational functions; *Data* describes input and output data types; and *Format* describes how those data are represented. The annotations available for each software entry depend on the metadata supplied by its source resources. Notably, similar to the RSEc and Galaxy, EDAM originates from life sciences, but continues growing into covering other sciences as well.

External cross-linking mechanisms are implemented to connect related metadata entries, promoting interoperability. For instance, tools available in Galaxy can be linked to their corresponding entries in bio.tools. These cross-linking mechanisms are described in detail in the RSEc documentation (https://research-software-ecosystem.org/docs).

The *content* repository holds the metadata commons as tool-centred bundles: each software entry has a dedicated directory containing one file per source, covering registry, packaging, container, workflow and benchmarking metadata as well as derived linked data representations. Together, these files capture information such as tool descriptions, versions, dependencies and associated publications. The *utils* repository provides the importers, converters, validation routines, and synchronisation scripts used by GitHub Actions workflows in the *content* repository.

In this implementation, lightweight integration denotes source-specific import into the content repository with minimal intervention beyond retrieval, formatting, and identifier-based placement. Such integrations preserve the native structure of upstream metadata and make it available as part of a tool-centred metadata bundle.

Deep integration denotes synchronisations in which the RSEc participates more actively in the metadata lifecycle: records are validated, transformed across schemas, semantically exported, or synchronised back to upstream services. The distinction is therefore not simply one of data volume or importance of the source, but of operational and semantic coupling between the RSEc and the external resource.

### Lightweight integration

#### Bioconda

Bioconda is a community-led distribution of more than 11,000 software packages for life sciences, using the Conda package manager [41]. It maintains a collection of recipes that simplify the installation of bioinformatics tools and allow for the automatic creation of container images for reproducible science. To ensure that tool descriptions remain current, the RSEc performs weekly automated synchronisations. The RSEc pulls metadata directly from Bioconda’s Git recipe repository, capturing essential details such as software versions and specific technical requirements. These data are then serialised as YAML.

#### BioContainers

BioContainers is a community-driven project that provides the infrastructure and guidelines to create, manage and distribute software containers. The project came from the idea of using container-based technologies such as Docker to ease distribution and use of scientific software. These containers are built through recipes provided by the community, and curated by the BioContainers maintainers. Upon accepting a new recipe into BioContainers, metadata are automatically extracted from the recipe and sent to the RSEc content repository through a pull request.

#### Debian

Debian is a community-developed operating system that distributes free and open-source software as curated packages. Its community maintains a large collection of packages for life-science and biomedical software, much of it maintained by the Debian Med team, and these packages are also available in derived distributions such as Ubuntu. Installing a tool through the system package manager gives researchers a tested, dependency-resolved version that is integrated with the rest of the operating system.

The RSEc imports metadata for all packages listed in the [Debian Med](https://blends.debian.org/med/) blend, which groups biology and medicine-related software regardless of the team maintaining each package, including prospective packages still being prepared for the archive. A weekly automated workflow queries the Ultimate Debian Database (UDD), a central resource that aggregates technical and descriptive metadata on all Debian packages. For each package, it retrieves the latest non-experimental version, descriptions, homepage, EDAM annotations, publication DOIs, registry cross-references, debtags and Popularity Contest usage statistics, and serialises them into YAML files.

#### OpenEBench

The OpenEBench Platform is an established ecosystem meant to support the scientific evaluation of bioinformatics research software driven by communities, as well as the technical monitoring of bioinformatics tools. This last part of OpenEBench is integrated with the RSEc, ingesting software metadata provided by the RSEc partners such as bio.tools, Galaxy, Bioconda and others. In addition, the OpenEBench technical monitoring platform provides a series of scientific software quality indicators, monitoring software accessibility, citation history and code repository metrics. These additional metrics are contributed to the RSEc metadata commons, and are also used to evaluate software FAIRness within the OpenEBench Software Observatory portal.

Although OpenEBench metrics are represented through a rich model described via JSON Schema, its developers are collaborating with RSEc metadata providers to align the model with other community-supported concepts and representations for tool descriptions, such as Bioschemas or CodeMeta [42]. Integrating OpenEBench with the RSEc links bioinformatics tools and workflows with benchmarking data of more than twenty scientific communities within and beyond ELIXIR. This bidirectional relationship strengthens the role of the RSEc as a metadata commons by connecting software description with software assessment, extending the ecosystem from findability and access to evidence-based comparison, reuse, and sustainability.

### WorkflowHub

WorkflowHub is a registry initiated within the EOSC Life project that supports scientists and researchers to share and publish computational workflows. The registry mirrors the real-world collaborative structures that lead to workflow creation and assigns credit accordingly, supporting the various stages of the workflow life cycle by integrating with a set of services and platforms that support workflows, and streamlining the process of improving computational workflow FAIRness. The WorkflowHub registration wizard supports rich metadata annotations and curation, allowing users to search for and add bio.tools entries as well as EDAM concepts such as topics and operations. Moreover, the automated annotation of Galaxy workflows with bio.tools identifiers is supported during registration: Galaxy software identifiers are extracted and matched to bio.tools identifiers that are embedded in the respective Galaxy software wrappers. The RSEc imports all public workflows from WorkflowHub and, where possible, links metadata to the existing RSEc corpus. A complete metadata set is stored in Turtle format. In addition, for each individual workflow, any available bio.tools identifiers are extracted and matched to the existing content of the RSEc. WorkflowHub workflow identifiers are added to the metadata recorded for each matched RSEc software tool.

#### BIII.eu

BIII.eu, the BioImage Informatics Index, is a community registry created within NEUBIAS, the Network of European BioImage Analysts, and maintained by Euro-BioImaging, the international organisation coordinating bioimaging facilities. It references multiple resources, including training material, datasets, and software. More than 1,450 software entries for bioimage analysis are available, written and maintained by practising image analysts rather than by the software’s authors: entries are contributed, reviewed and curated by community members, with each entry recording the curator responsible for it and the attribution terms its contributor asks users to observe. This orientation shapes what the registry describes by providing, alongside the usual identity and licensing metadata, the platform a tool runs on, the image dimensions it supports, the level of user interaction it requires and, where a tool forms one step of a larger analysis, the workflow it belongs to. This selection of properties is formed by what a data analyst needs in order to judge whether a component fits a particular imaging problem. BIII publishes each software entry as Schema.org/Bioschemas JSON-LD.

### Deep integration

#### bio.tools

bio.tools is a community registry for describing and discovering bioscientific software and data resources. Its integration with the RSEc keeps information consistent across the entire network. A bidirectional synchronisation bridge [24] ensures that modifications are shared between systems in real-time: an update made in bio.tools is immediately reflected in the RSEc repository, and any correction made within the repository is instantly propagated back to bio.tools, subject to protected-field checks and API authentication. The bridge also serves as a backup mechanism: an automated process checks the entire collection to ensure all records are fully aligned, providing a safeguard in case an individual update fails to process.

#### Bioconductor

Bioconductor is an open-source project that provides over 2,400 packages for biological data analysis in the R programming environment, within a quality-controlled and community-maintained framework. It has been integrated with the RSEc [43], to improve how these tools are found and used by the wider scientific community. Weekly automated updates collect metadata from the Bioconductor package release API and citation records and, through a merging workflow, update the metadata curated by the Bioconductor community, like software versions and reference citations, while preserving bio.tools specific information such as EDAM annotations. The goal is to achieve fully automated synchronisation by enabling a complete description of Bioconductor packages that covers most of the bio.tools data model.

#### Galaxy and the Galaxy CoDex

The Galaxy CoDex (https://galaxyproject.github.io/galaxy_codex) [44] is a centralised catalogue of resources within the Galaxy ecosystem. It aggregates structured metadata on Galaxy tools, workflows, training materials, and associated citations.

Regarding tools, Galaxy currently integrates more than 10,000 tool wrappers that provide standardised access to underlying command-line software [17], but the metadata describing these tools is scattered across multiple sources. The CoDex consolidates it by retrieving structured metadata from the wrapper definitions in selected repositories, together with packaging and versioning information, EDAM operation and topic annotations, and cross-references to external registries such as Bioconda and bio.tools. It also gathers usage data from the main public Galaxy servers (usegalaxy.org, usegalaxy.eu, usegalaxy.fr, and usegalaxy.org.au), which provide insight into real-world adoption, and records the relationships between tools and the workflows or Galaxy Training Network tutorials that use them. For workflows, the CoDex includes over 7,000 workflows pulled from WorkflowHub and the public Galaxy instances.

Both the tool suites and the workflows catalogued in the CoDex are imported into the RSEc as datasets, so that all information present in the CoDex is also available in the RSEc.

## Conclusion

The convergence of design principles between the RSEc and parallel efforts such as the LUMEN software catalogue [38], particularly with respect to automation, identifier pluralism, and reliance on repository-centric metadata, suggests that these challenges and solutions are general to research software ecosystems rather than domain-specific. Consequently, the model implemented by the RSEc is not restricted to the life sciences, but can be applied in interdisciplinary or disciplinary contexts where interoperable and authoritative metadata infrastructures are required.

Sustainability remains a challenge. The architecture of the RSEc reinforces its sustainability through a reciprocal value model: metadata providers benefit from increased visibility and programmatic discoverability of their software through downstream services, creating a self-sustaining cycle of community contribution and data improvement. Although the RSEc has a minimal maintenance footprint, its Strategic Committee remains focused on ensuring its long-term sustainability.

In addition, the RSEc aims to provide a space for the attribution and crediting of curation work, thereby acknowledging the scholarly contribution inherent to this essential activity. An impact-factor equivalent for software has yet to be established.

## Data availability

The RSEc metadata commons is archived on Zenodo [45] (version v2026.10, https://doi.org/10.5281/zenodo.23798643; all versions: https://doi.org/10.5281/zenodo.23798642) and developed in a public Git repository at https://research-software-ecosystem.org/git/metadata-commons. The deposit contains the data/ directory, one sub-directory per software tool holding one file per source together with the derived JSON-LD and Turtle files. Counts reported in this article correspond to the October 2026 release. The analyses in Supplementary Notes 1 and 2 were run on the content repository at commit cdbd4690 (12 October 2026), 133 commits before that release.

## Code availability

The code that contains continuous integration scripts and pipelines is available at https://research-software-ecosystem.org/git/utils.

Source figure data and plotting scripts are available at https://research-software-ecosystem.org/git/rsec-paper-figures.

The source code for the SPARQL endpoint that allows querying the linked data graph is available at https://research-software-ecosystem.org/git/sparql-endpoint and the web query interface source code at https://research-software-ecosystem.org/git/sparql. The command-line tool Shelley is available at https://github.com/Sydney-Informatics-Hub/shelley.

## Funding

This work was funded by ELIXIR, the European research infrastructure for life-science data, through the Commissioned Services 2021-ToolsEcosystem and 24-TECHNOLOGY-TOOLS (ELIXIR Tools Platform 2024–26 work plan, https://doi.org/10.5281/zenodo.16993902), BioHackathon Europe projects, and Travel Grants and Staff Exchanges.

This work is supported by Australian BioCommons, which is enabled by NCRIS via Bioplatforms Australia. BioShell is a service provided by Australian BioCommons and Sydney Informatics Hub, University of Sydney. BioShell is funded by NCRIS via Bioplatforms Australia. The authors acknowledge the technical assistance provided by the Sydney Informatics Hub, a Core Research Facility of the University of Sydney and Australian BioCommons.

This work received state aid managed by the National Research Agency under France 2030 for the French Institute of Bioinformatics (IFB), founded by the Investments for the Future Program, number ANR-11-INBS-0013, as well as for structural research equipment / EQUIPEX+ with reference ANR-21-ESRE-0048.

German Federal Ministry of Education and Research, BMBF (031 A538A de.NBI-RBC); Ministry of Science, Research and the Arts Baden–Württemberg (MWK) within the framework of LIBIS/de.NBI Freiburg.

This work was supported by the Italian National Recovery and Resilience Plan (PNRR) project ELIXIRNextGenIT (R0000010).

## Author contributions

Conceptualization: S.C.-G., B.G., J.H., M.K., S.Ma., M.A.T., H.M.

Formal analysis: A.G., C.R.

Funding acquisition: B.G., O.J.R.G., S.C.-G., J.H., M.K., M.P., V.S., H.M.

Methodology: M.A., B.B., M.B., S.C.-G., S.C., M.D., J.M.F., A.G., C.G., B.G., O.J.R.G., H.I., M.K., A.M.,

K.M., S.Mö., M.P., P.P.-G., D.R., C.R., O.S., V.S., S.S.-R., P.Z., H.M.

Project administration: M.A., J.H., H.M.

Resources: M.D., B.G., H.I., F.J., M.K., A.M., K.M., S.Mö., M.O’B., M.P., P.P.-G., Y.P.-R., O.S., V.S., S.S.-R., P.Š., M.S.-T., H.M.

Software: M.A., B.B., M.B., S.C., S.D., A.G., J.Ll.G., C.G., O.J.R.G., A.H., J.M.F., H.I., F.J., M.K., A.K., A.M.,

K.M., S.Mö., M.O’B., S.O., M.P., P.P.-G., Y.P.-R., D.R., C.R., M.S.-T., M.A.T., F.Z., O.Z., P.Z., H.M. Supervision: S.C.-G., A.G., B.G., O.J.R.G., H.M.

Validation: P.Š.

Visualisation: M.A., M.S.-T., O.J.R.G., H.M.

Writing – original draft: M.A., B.B., M.B., A.G., O.J.R.G., A.M., H.M.

Writing – review & editing: M.A., B.B., M.B., S.C.-G., S.C., S.D., M.D., A.G., J.Ll.G., C.G., B.G., O.J.R.G.,

J.H., A.H., J.M.F., H.I., F.J., M.K., A.K., S.Ma., A.M., K.M., S.Mö., M.O’B., S.O., M.P., P.P.-G., Y.P.-R., D.R., C.R., O.S., V.S., S.S.-R., P.Š., M.S.-T., M.A.T., J.T., F.Z., P.Z., H.M.

## Acknowledgements

This work has benefited from the volunteer expert curation of many open-source software communities, including Debian, Bioconda, and Galaxy.

The authors thank Xènia Pérez Sitjà for contributing to the creation of the original figure describing the ELIXIR Research Software Ecosystem. The authors would also like to thank Clare Garrard and Manthos Pitoulias for coordination support, Peter Maccallum for strategic oversight, Finn Bacall for the contributions to WorkflowHub, Andreas Tille for the integration with the Debian community, and Jon Ison and Piotr Chmura for their contributions to the beginnings of the RSEc.

