## Supplementary Note 1 for "A shared metadata commons for federated research software discovery and reuse"

### Supplementary Note 1 - RSEc-CZ literature coverage analysis


**Summary.** This analysis estimates the proportion of software mentioned in the biomedical literature that is described in the Research Software Ecosystem (RSEc) metadata commons [1]. Coverage by bio.tools [2] was assessed separately on the same samples to measure the additional coverage provided by aggregation. The sampling frame was CZ Software Mentions v11 [3, 4], restricted to life sciences journals in the PMC-OA Commercial subset and to articles published between 2017 and 2021. After excluding sampled items classified as non-software, bio.tools covered **62.9%** of mentions and **49.1%** of distinct entities. The corresponding RSEc estimates were **67.8%** and **57.6%**. Aggregation therefore increased coverage by **4.9 percentage points by mention and 8.5 by entity**. Both arms are matched by the same eight rules (§3, Step 5). It also provided records for an installable package, a container image or a hosted instance for 68% of the mentions already described by bio.tools.

**Conclusion.** Aggregation increased coverage and provided additional metadata on software deployment. The increase is larger for distinct entities than for mentions, which is consistent with frequently mentioned software being well covered by a single registry and the long tail less so. Its size also depends on the unaudited expert-review tier: without that tier the increase is 2.9 points by mention and 4.7 by entity (§4.1). The sign is not in question on either measure. The proportion with additional deployment metadata was larger than the increase in coverage, although the two measures have different denominators. Approximately one third of mentions and two fifths of distinct entities in the sampled literature were not described by any included RSEc source.


#### 1. Scope of the measurement

The proportion of all life sciences software described in the RSEc cannot be estimated directly. Some software is unpublished or no longer accessible. This analysis therefore measures coverage of software mentioned in biomedical articles: the proportion of sampled mentions or entities that can be matched to a registry record. The reference population is software mentioned in the literature, rather than all software developed or used in the life sciences.

##### 1.1 Software mentions and software entities

Software use is unevenly distributed. A small number of tools accounts for most use, while many tools are rarely mentioned [5]. We therefore report two measures. Coverage *by mention* is the proportion of software mentions that can be matched to registry records. It weights tools by their frequency of mention. Coverage *by entity* is the proportion of distinct software packages that can be matched, giving each sampled entity equal weight. These measures distinguish coverage of frequently mentioned software from coverage of distinct software entities.

##### 1.2 Separate scoring of the RSEc and of bio.tools

The RSEc aggregates metadata about software from bio.tools [2], Bioconda [6], BioContainers [7], Debian Med [8], Galaxy [9], Bioconductor [10] and BIII [11]. Coverage was assessed for both the combined RSEc index and bio.tools alone, its largest contributor, using the same sampled items. The difference between these estimates measures the additional coverage provided by aggregation.

##### 1.3 RSEc sources excluded from the analysis

Three RSEc sources were excluded. WorkflowHub [12] and the Galaxy workflow collection were excluded because CZ Software Mentions extracts tool names from methods sections. This sampling frame identifies tools used within workflows rather than the workflows themselves. OEB Metrics (OpenEBench, [13]) was excluded because its entries are derived from other sources, mainly bio.tools, for technical monitoring. It therefore provides no additional tool identifiers for this analysis. Removing these three sources did not change the identifier matches.

#### 2. Choice of corpus

The analysis uses CZ Software Mentions [3, 4], a dataset of software mentions extracted from biomedical articles. It was selected for three reasons. First, its source, PMC-OA, provides an open-access corpus relevant to the life sciences. Second, it includes an independently produced linking layer. Mentions are disambiguated to entities with repository URLs, package URLs, homepages and RRIDs [14]. Third, the dataset is distributed under CC0, permitting the redistribution of derived data.

In bioinformatics, named-entity recognition of software mentions has been reported to achieve performance comparable to inter-annotator agreement [15]. The annotation results for this analysis are reported in Section 4.5.

The corpus was assembled in October 2021. The estimates therefore concern software mentioned in articles published up to that date. Both the RSEc and bio.tools have expanded since then.

A larger edition of the same dataset has since been released, covering Europe PMC, bioRxiv and medRxiv to mid-2023 with approximately 46.9 M disambiguated mentions against the 14.8 M used here [16]. It was not used, for two reasons. It postdates the analysis, and its disambiguated files carry no publication date, so the 2017–2021 window in Step 2 cannot be applied without resolving several million identifiers against an external service. Its corpus is also differently composed, being open-access and including preprints, so it would not be a drop-in replacement for the PMC-OA Commercial subset.

#### 3. Protocol

The analysis comprised registry indexing, corpus filtering, sampling, automatic matching and annotation of unresolved items. The same samples were matched against the combined RSEc index and bio.tools alone. The following steps describe the procedure.

##### Step 1. Construction of the registry index

The index was built from the RSEc content repository at commit `cdbd4690` (2026-10-12), 133 commits before the v2026.10 release deposited under [1]. This commit is the reference version for reproducing the analysis. Records were read from the directories populated by each source. Bioconda, Bioconductor, Galaxy and Debian Med were read from the `imports/<source>/` staging directories. Promotion to `data/<tool>/` was incomplete, covering 15% of imported Bioconda records, 19% of Debian Med records, 26% of Galaxy records and 52% of Bioconductor records. bio.tools, BioContainers and BIII were read directly from `data/<tool>/`. Records in `imports/` have not all passed the checks required for promotion. The per-source results in §4.3 therefore describe records published by each source, rather than records verified by the RSEc.

Cross-references were read from the fields documented at https://research-software-ecosystem.org/docs: `extra.identifiers` for Bioconda and BioContainers, `registries` for Debian Med, `bio.tool_ID` and `Suite_conda_package` for Galaxy, and download URLs on `anaconda.org/bioconda/` and `tracker.debian.org/pkg/` for bio.tools. Records sharing a directory were not treated as evidence of equivalence, because directory placement reflects an earlier curation decision. Explicit source assertions, such as a conda recipe containing `biotools:abyss`, were used instead. Bioconductor provides no cross-link field and was linked through URLs shared with other records.

#### Step 2. Filtering of the frame

Mentions were restricted to articles published between 2017 and 2021. Two groups were removed: mentions without a disambiguated entity, which could not be matched, and mentions classified as non-software. The latter included databases, reference datasets, operating systems, assay kits and reporting checklists. The exclusion list (`fixtures/non_software.tsv`) was applied without reference to registry membership, to avoid defining software on the basis of its presence in the registries being evaluated.

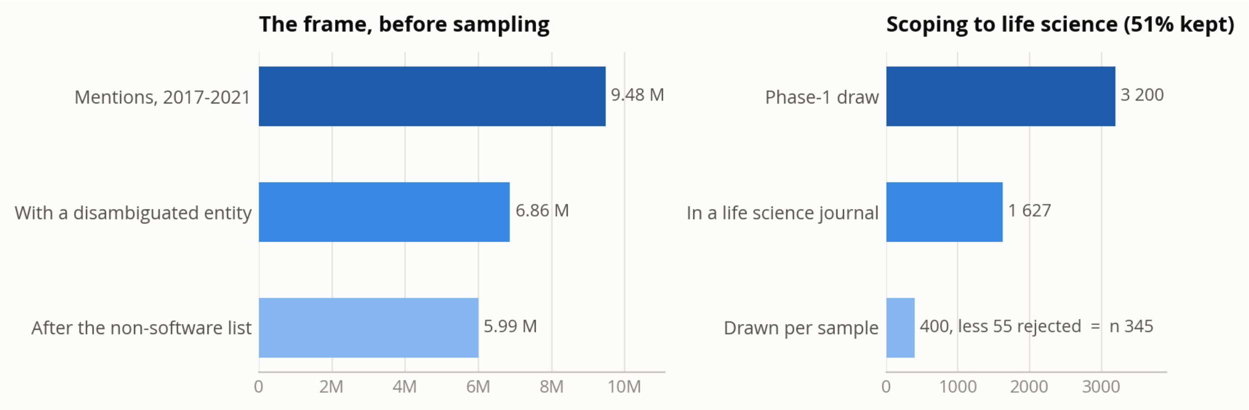



**Figure S1.** Filtering and scoping of the sampling frame. Of 9.48 M mentions in the study period, 2.62 M lacked a disambiguated entity and 0.87 M were classified as non-software, leaving 5.99 M mentions. The right panel shows journal scoping (Step 3) and subsequent rejection of non-software items (Step 2b). The panels use different units – millions of mentions on the left, sampled mentions on the right – so their bar lengths are not directly comparable. The rejected draws are those a later round found were never software; they were discarded whether or not they had matched. The mention sample is shown, and the entity sample loses 58 of 400.

#### Step 2b. Rejection of entities adjudicated as non-software

The expert review in Step 7 classified 108 of the 407 unmatched items as non-software. These items represented 97 distinct terms not covered by the initial exclusion list. They included named-entity recognition artefacts (`(ANOSIM`, `R-package`), statistical methods (`lasso`, `KNN`, `AdaBoost`), journals (`PLoS ONE`) and instruments (`NanoZoomer`). The terms were recorded in `fixtures/non_software_adjudicated.tsv` and excluded from all sampled items, regardless of match status. Excluding them only from unmatched items would increase the estimated coverage by design.

These terms were identified after annotation. They were therefore removed by rejection after sampling, rather than by filtering the frame again and drawing new samples. Removing out-of-scope items from a uniform sample retains a uniform sample of the restricted frame and preserves the existing annotations. This removed 55 of the 400 mention draws and 58 of the 400 entity draws, giving $n = 345$ and $n = 342$, respectively, with correspondingly wider intervals. Although rejection was applied independently of match status, all 97 terms were identified among unmatched items. Non-software items among matched records were not systematically reviewed (§5, limitation 2).

##### Step 3. Two-phase scoping to the life sciences

PMC-OA includes articles outside the life sciences. Classifying all 5.99 M mentions by journal would require millions of metadata lookups. We therefore used a two-phase design. A first-phase sample of 3,200 mentions was drawn, and the journals were classified using `fixtures/journal_scope.tsv`. The in-scope items formed the pool for both final samples. Of the 3,200 draws, 1,627 (51%) were in scope; four journals had unknown scope.

The entity sample was drawn from entities represented in this scoped mention pool. Rarely mentioned entities were therefore less likely to enter the pool. The resulting entity estimate is biased towards commonly mentioned software. The direction of the bias is argued rather than bounded, so the estimate is probably too high but is not an upper bound (§5, limitation 3).

##### Step 4. Sampling

Sample A comprised 400 entities drawn uniformly from the 1,044 distinct entities in the pool. Sample B comprised 400 mentions drawn uniformly from the 1,627 mentions, weighting tools by their frequency of mention. After the rejections in Step 2b, the samples contained $n = 342$ entities and $n = 345$ mentions. At coverage near 50%, these sample sizes give 95% intervals of approximately $\pm 5$ percentage points. The random seed was 20261027, and is recorded in `result.json` so that a re-run cannot quietly become a different study.

##### Step 5. Matching rules

Matching rules were applied in priority order. Processing stopped at the first match, and the rule responsible was recorded. The order was: (1) bio.tools identifier; (2) RRID; (3) DOI; (4) repository URL; (5) homepage, download or package URL; (6) a URL in the sentence containing the mention; (7) a citation to the candidate tool’s publication in the article’s reference list, resolved through Europe PMC [17]; and (8) a normalised name match.

**Both arms use this ladder.** The same eight rules, in the same order, are applied to the combined RSEc index and to bio.tools alone; only the index being searched differs. This matters because the quantity of interest is the gap between the two arms, so any rule given to one and not the other is a rule whose yield is credited to aggregation rather than to the registry that could also have answered it. An earlier version of this analysis matched bio.tools by a shorter ladder with no DOI rule and no homepage rule; §4.1 records what that cost.

One rule is not identical between the arms, and cannot be. Rule 7 asks whether the article cites the candidate tool’s own publication. The bio.tools index holds tools, so where several tools share a name and the article cites more than one of their publications, the citation cannot choose and the draw goes to annotation. The RSEc index holds *sources* under a name rather than tools, so it has no equivalent question to ask and credits every source holding the name once a cited identifier matches. No draw in either sample reaches the ambiguous branch, so this moves no reported number; it is stated because the two ladders are otherwise identical and a reader is entitled to know where the exception is.

Rules 1–7 use identifiers and were applied automatically. Rule 8 generated candidates for annotation. Software names such as STAR, CAT, LAST, SALMON, MAP, ATLAS, SAS and PRISM can refer to different tools or occur as ordinary words. Name matches therefore required review of the surrounding text.

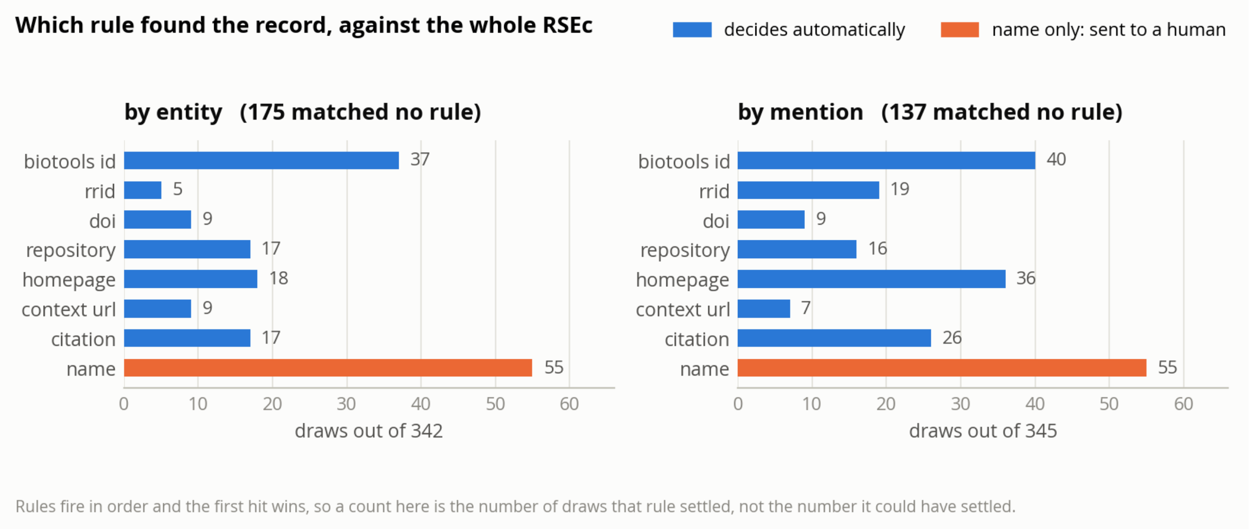


**Figure S2.** Number of sampled items matched by each rule, for the combined RSEc index. Both arms run the same ladder, so bio.tools has a breakdown of its own; it is recorded in `result.json` under `rule_breakdown` and is not drawn here. Rules were applied in order, and each item was assigned to the first successful rule. Name matching resolved 55 entity draws and 55 mention draws that had no identifier match. In the mention sample, homepage URLs (rule 5) resolved 36 draws, compared with 40 resolved by bio.tools identifiers.

The annotation worksheets included two additional sources of candidate information, neither of which determined matches automatically. The first was name matching after removing version suffixes. For example, the bio.tools name `RELION-5` does not match the unmodified name RELION. The second comprised package candidates from Bioconda console-script declarations and the Debian binary index. These can identify commands such as `HTSeq-count` that are not recorded as tool names. Command names were subject to the same annotation requirements as other name matches.

##### Step 6. Adjudication of name hits

The worksheet contained 157 items. For each item, the annotator reviewed the mentioning sentence, candidate records and package candidates to determine whether a record described the software mentioned. If the correct record was not among the candidates, the annotator supplied an identifier. The same matching rules were applied to this identifier, and the match was counted only for registries in which it resolved. All 157 items were annotated: 124 candidates were confirmed and 33 were rejected.

The worksheet was built before the matching ladders were made symmetric (§3, Step 5) and has not been rebuilt, because rebuilding it would discard the annotation. Some of its rows are now unnecessary: a draw the symmetric ladder settles by identifier never reaches the name rule, so its decision is not consulted. For three draws the identifier evidence contradicts a decision the annotator had recorded — `COMET` and `RStudio` by homepage, `BEAT` by DOI — and the identifier takes precedence, as it does for every other draw. The annotator was rejecting a name candidate in each case, which is weaker evidence than the one that replaced it.

##### Step 7. Expert review of unmatched items

Failure to match an item does not establish its absence from the RSEc, because the automatic rules depend on the identifiers and links available in the corpus. All 407 unmatched items were therefore submitted for additional review using a second worksheet. The review included a human pass and an LLM pass with access to the literature. Reviewers were required to supply an identifier for any recognised item, rather than an unsupported assertion of presence.

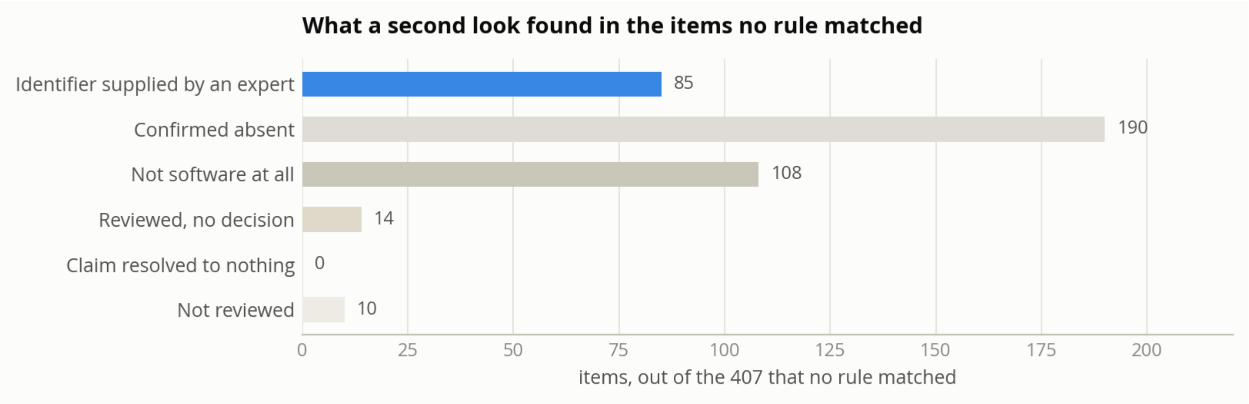


**Figure S3.** Of the 407 unmatched items, 85 received an identifier, 190 were confirmed absent, 108 were found not to be software, 14 were reviewed without a decision, and 10 were not reviewed. All supplied identifiers resolve. This worksheet is where the exclusion list came from. Items judged not to be software are not struck out of this figure – scrutinising only the absent side would raise coverage by construction – but they are rejected from every draw of the sample, matched or not (Figure S1, right panel).

The 108 non-software items corresponded to the 97 terms in Step 2b. These terms were excluded from all sampled items, regardless of match status.

The 14 undecided items are scored as absent, as are the 10 not reviewed. Six of the 14 carry an identifier the reviewer offered without committing to it; these identifiers were not followed, because only a `yes` is treated as a claim. The effect is to lower the reported coverage by at most these items, which is the conservative direction.

##### Step 8. Independent second annotation

A subset of 100 of the 157 name-match items was independently annotated. The decision fields (`found_id`, `decision`, `annotator`, `notes`) were removed before the rows were provided to the second annotator. This annotator was an LLM with access to the RSEc content repository and no access to the first annotator’s decisions. Agreement is reported in §4.5.

The independence here is of the first annotator’s decisions, not of the analysis. The second annotator is the model that also produced the analysis code and performed the expert review of unmatched items (§7), so a systematic error shared by those steps would not be detected by this comparison. The agreement threshold in §4.5 was specified with a second human annotator in mind.

Coverage was recalculated after substituting the second annotator’s decisions for the 100 shared items. The first annotator remained the annotator of record, and the two sets of estimates are reported separately in the tables and as points with intervals in Figure S4, which draws its bars from the annotator of record and the second annotator as a hollow marker. The two are not averaged: the spread between them is a property of the annotation, and a mean would put a number on the figure that appears in none of the tables.

#### 4. Results

#### 4.1 Coverage estimates

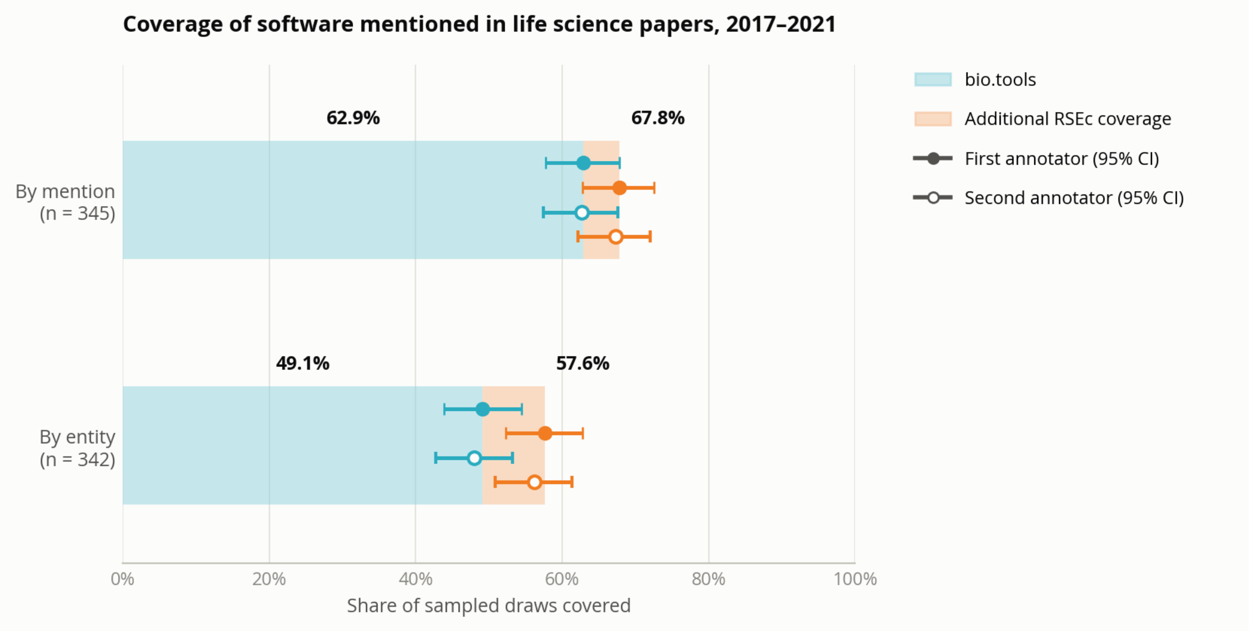


**Figure S4.** Coverage of software mentioned in life sciences articles (2017–2021, CZ Software Mentions [4]) by the RSEc and by bio.tools alone. Coverage is estimated by mention (occasions software is named; n = 345) and by distinct entity (unique software packages; n = 342). Stacked bars and their percentage labels show the annotator of record’s estimates, the same values as Table S1: cyan is bio.tools coverage, and orange extends the bar to total RSEc coverage. The horizontal scale runs from 0 to 100%, because a bar length read against a truncated baseline overstates the differences it shows. Overlaid points and 95% Wilson intervals [18] show bio.tools (cyan) and total RSEc coverage (orange) for both annotators; the intervals apply to the individual annotators’ estimates, not to the difference between them or to the additional coverage. Neither this figure nor Table S1 reflects the matching sensitivity in §4.1; both arms are drawn as published.

Filled markers show estimates based on the author’s name-match annotations. Hollow markers show estimates recalculated after an LLM independently reviewed 100 of these items without access to the author’s decisions. This second annotation assesses the reproducibility of ambiguous matching decisions and their effect on estimated coverage. Within each bar, points are ordered from top to bottom as first annotator bio.tools, first annotator RSEc, second annotator bio.tools, and second annotator RSEc. The RSEc index excludes WorkflowHub, Galaxy workflows and OpenEBench metrics in this analysis; bio.tools is the largest of the included sources.

**Table S1 | Coverage estimates.** The annotator of record’s coverage of sampled draws by the RSEc and by bio.tools alone, with 95% Wilson intervals, and the percentage points that aggregation adds.

| | RSEc | bio.tools | contribution of aggregation |
| --- | --- | --- | --- |
| **by mention** | **67.8%** [62.7, 72.5] | **62.9%** [57.7, 67.8] | +4.9 points |
| **by entity** | **57.6%** [52.3, 62.7] | **49.1%** [43.9, 54.4] | +8.5 points |

The table reports the annotator of record’s estimates. The RSEc covered approximately seven in ten mentions, while bio.tools covered approximately half of the distinct entities. With the second annotator’s decisions, the corresponding table entries were 67.2, 62.6, 56.1 and 48.0%. Differences between annotators ranged from 0.3 to 1.5 percentage points. Recalculation therefore provides a direct measure of the effect of annotation differences on coverage, in addition to the agreement coefficients in §4.5.

Aggregation increased coverage by 4.9 percentage points by mention and 8.5 by entity. This increase reflects records from additional sources; OEB Metrics, which derives its entries from other sources, was excluded (§1.3). Coverage by mention exceeded coverage by entity by approximately ten percentage points for the RSEc and by approximately fourteen for bio.tools, indicating lower coverage of less frequently mentioned software. The sampling design may underestimate this difference (§5).

The increase is roughly twice as large by entity as by mention. Frequently mentioned software is largely in bio.tools already, so aggregation has little room to add there; the entities that only another source describes are drawn disproportionately from the long tail, where each counts once.

*What the matching rules cost before they were made symmetric.* These numbers replace an earlier version of this analysis in which bio.tools was matched by a shorter ladder with no DOI rule and no rule matching the corpus `homepage_url` field. That version reported bio.tools at 59.4% and 48.0% and an increase of 8.4 and 9.6 points. Granting the baseline the two missing rules raises its identifier matches from 98 to 144 by mention and from 73 to 100 by entity, and removes 3.5 points of the mention-wise increase and 1.1 of the entity-wise. The difference was an artefact of the procedure, not a property of the registries, and the figures in this note are the symmetric ones. `biotools_symmetry.py` now serves as a check on that symmetry: it asks each source the identifier question independently of the ladder and agrees with the ladder to within one draw.

*The expert-review tier.* Expert-supplied identifiers contribute 9 to 14 percentage points and have not been independently audited (§5, limitation 7). Restricting both arms to identifier and adjudicated matches gives 56.5% against 53.6% by mention and 43.9% against 39.2% by entity, an increase of 2.9 and 4.7 percentage points rather than 4.9 and 8.5. The unaudited tier therefore carries a substantial share of the remaining difference, and the increase is better read as a range than as a point. Approximately one third of mentions and two fifths of entities had no match in any included RSEc source. These proportions may underestimate the coverage gap because of the sampling and exclusion procedures. In particular, the completeness of non-software exclusion remains unmeasured (§5, limitation 2).

#### 4.2 Evidence underlying each estimate

Matches were supported by three types of evidence, with different levels of independent verification.

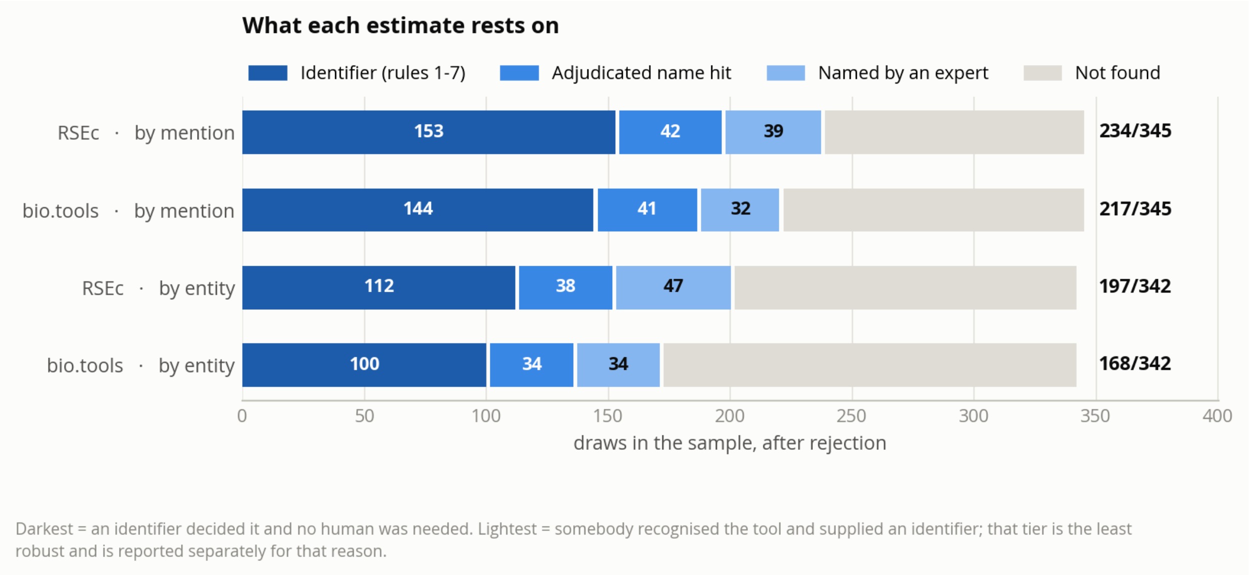


**Figure S5.** Evidence supporting the coverage estimates. The darkest shade shows automatic identifier matches, the middle shade shows name matches confirmed by annotation, and the lightest shade shows initially unmatched items resolved using identifiers supplied during expert review.

**Table S2 | Evidence behind each estimate.** Matched draws split by the evidence that settled them: the automatic identifier rules, name matches confirmed by adjudication, and items recovered from identifiers supplied during expert review.

| | identifier | adjudicated | expert recall | total / n |
| --- | --- | --- | --- | --- |
| mention · RSEc | 153 | 42 | 39 | 234 / 345 |
| mention · bio.tools | 144 | 41 | 32 | 217 / 345 |
| entity · RSEc | 112 | 38 | 47 | 197 / 342 |
| entity · bio.tools | 100 | 34 | 34 | 168 / 342 |

Identifier matches accounted for 57–65% of RSEc matches and 60–66% of bio.tools matches. The remaining matches required annotation or expert review. These categories are reported separately because they differ in reproducibility. An identifier match can be checked against the source record, whereas an annotated or expert-supplied match also depends on an interpretation of the mention (§4.5).

The two arms now rest on identifier evidence to a similar degree. Under the earlier asymmetric ladder bio.tools showed 98 and 73 identifier matches, or 44–48% of its matches, which read as a property of the registry when it was a property of the rules it was given.

Two quantities in this note could each be described as “matched to bio.tools by identifier”, and they are not interchangeable:

**Table S3 | Two counts of bio.tools identifier matches.** The two are not interchangeable: one stops at the first rule to fire, the other asks every source independently.

| quantity | mention | entity | where |
| --- | ---: | ---: | --- |
| the bio.tools ladder, stopping at the first rule to fire | 144 | 100 | Table S2, §4.4 |
| bio.tools named among the sources of an RSEc identifier match | 117 | 94 | §4.3 |

The second is restricted to draws the RSEc ladder itself resolved and attributes them across sources, so it is the smaller of the two. Earlier versions of this note carried a third, from a per-source query made independently of the ladder; it existed because the asymmetric ladders made the ladder’s own count unusable for the comparison in §4.4, and it is gone now that §4.4 conditions on the ladder. `biotools_symmetry.py` still runs that query as a check: it agrees with the ladder to within one draw of 345, where before the ladders were made symmetric the two differed by 45 and 27.

#### 4.3 Distribution of matches across sources

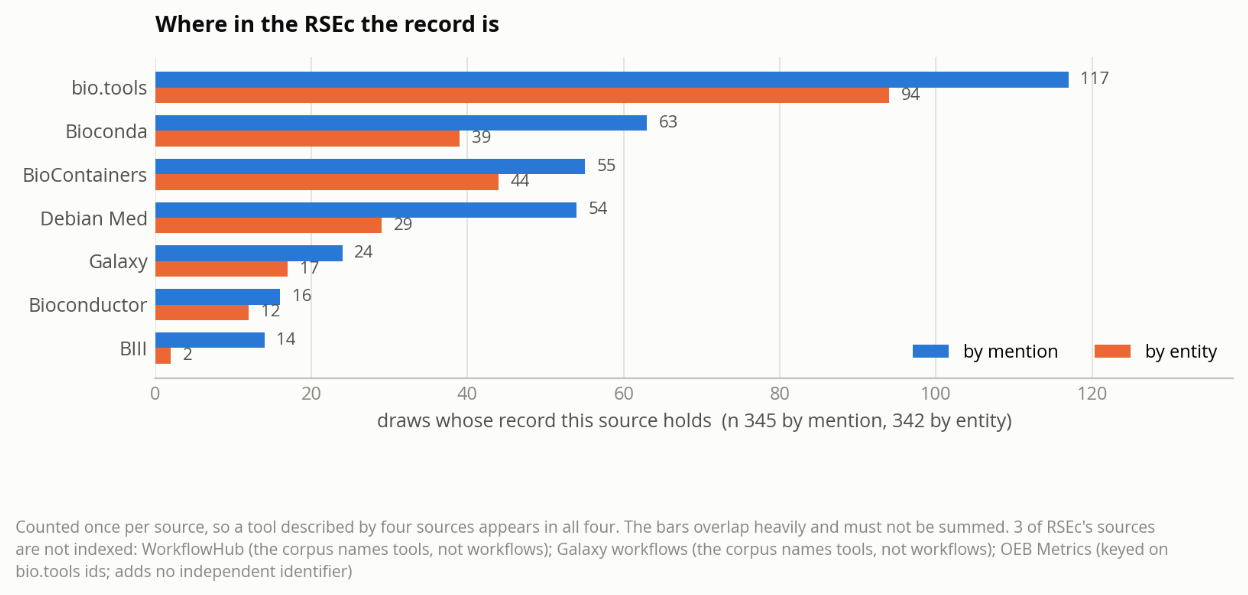



**Figure S6.** Distribution of matches across RSEc sources, at the identifier stage only. The bars rest on the 153 mention draws and 112 entity draws the RSEc ladder resolved by identifier, not on the 234 and 197 matches of §4.1, which include annotated and expert-supplied matches that carry no source attribution. A tool is counted in every source that describes it, so the source counts overlap and cannot be summed to obtain total coverage.

bio.tools accounted for the largest share of identifier matches. Bioconda (63 mention draws), BioContainers (55) and Debian Med (54) contributed similar numbers, each matched through its own identifiers. Galaxy and Bioconductor contributed smaller shares. BIII, which describes bioimaging software, covered 14 mention draws and two entity draws. Its small entity share reflects the predominance of sequence-analysis software in this corpus. The three sources excluded in §1.3 are not shown.

#### 4.4 Complementarity beyond presence

The preceding analyses measure whether software is described in the index. Software discovery also depends on information about installation, execution and maintenance. We therefore assessed the additional metadata available from other RSEc sources for items already matched to bio.tools by identifier. This analysis measures complementary descriptions of the same tools, rather than additional tool coverage.

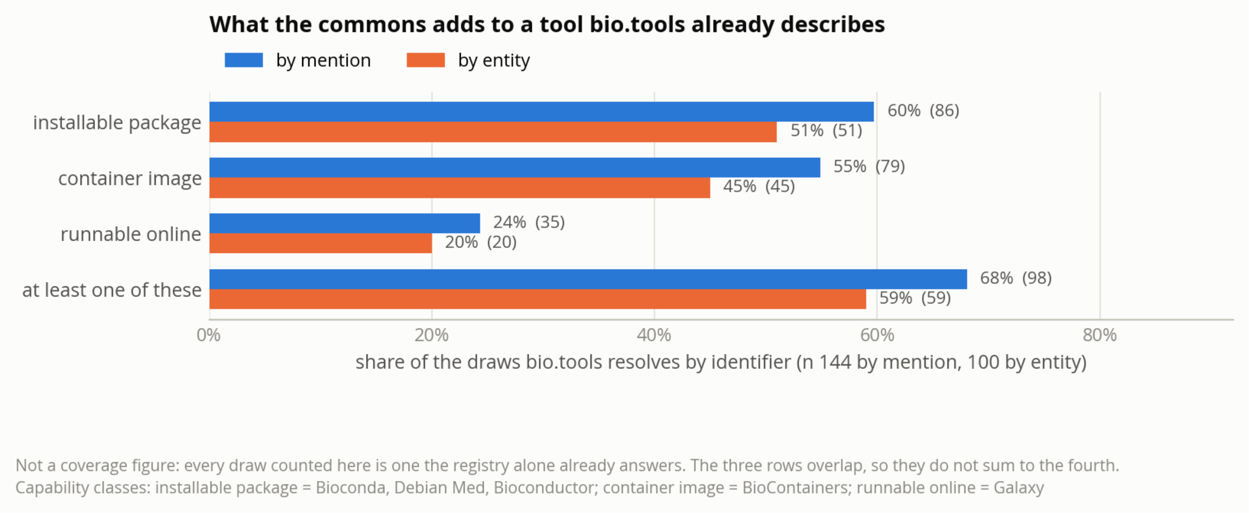


**Figure S7.** Additional deployment metadata for items matched to bio.tools by identifier. The subset is the bio.tools ladder’s own identifier matches, the 144 and 100 draws of §4.2. Percentages refer to this subset, rather than to the full coverage samples. The three deployment categories overlap.

**Table S4 | Capability the commons adds beyond presence.** Of the draws bio.tools already describes, the share for which the RSEc also holds a deployment record. The three categories overlap.

| description the commons adds | by mention (n = 144) | by entity (n = 100) |
| --- | --- | --- |
| an installable package (Bioconda, Debian Med, Bioconductor) | 59.7% (86) | 51.0% (51) |
| a container image (BioContainers) | 54.9% (79) | 45.0% (45) |
| a runnable online instance (Galaxy) | 24.3% (35) | 20.0% (20) |
| **at least one of these** | **68.1% (98)** | **59.0% (59)** |

Aggregation increased coverage by 4.9 percentage points by mention and 8.5 by entity (§4.1). Among items already described by bio.tools, other sources provided a deployment record for 68% of mentions and 59% of entities. These proportions are seven to fourteen times the numerical coverage increments, but the denominators differ: coverage is measured across the full samples, while deployment metadata is assessed only among items matched to bio.tools.

The deployment categories indicate that a source contains a record of the relevant type. They do not establish that a package builds, a container is current or a Galaxy instance is accessible. Only identifier matches were included. The installable-package category is particularly sensitive to the completeness of source imports (Step 1).

Monitoring metrics were not assessed. OpenEBench can provide these metrics, but was excluded from the coverage analysis (§1.3) because it contributes no additional tool identifiers. This exclusion limits the assessment of complementary metadata: a source may support tool evaluation without adding new tools. Assessing this contribution would require a sampling frame based on user queries rather than publication mentions.

##### 4.5 Inter-annotator agreement

For the 100 independently annotated items, raw agreement was **83%** and Cohen’s $\kappa$ was **0.499**. The protocol specified $\kappa \approx 0.8$ as the threshold below which the matching rule should be revised and annotation repeated. The observed value did not meet this threshold.

**The pre-specified remedy was not applied, and this is a deviation from the protocol.** It is recorded here rather than resolved for two reasons. The second annotator is a language model, not the second human the threshold was written for (§3, Step 8), so a failed threshold does not by itself show that the rule is unreliable between human annotators. And the quantity the threshold protects is the coverage estimate, which was measured directly by recomputing it under the second annotator’s decisions; the result, below, is a shift of at most 1.5 percentage points. Neither argument discharges the protocol. A reader who requires the pre-specified standard should treat the name-adjudicated tier of Figure S5 — 42 and 41 mention draws, 38 and 34 entity draws — as not meeting it, and read the identifier-only rows as the part of the estimate that does.

The unequal distribution of decisions affects $\kappa$ [19]. The first annotator classified 82 of the 100 items as positive. With the observed annotator marginals, the chance-agreement term was 0.66. Gwet’s AC1 was **0.795** for the same items [20]. Its chance-agreement term depends on the overall distribution of decisions rather than on the separate annotator marginals. AC1 is reported alongside $\kappa$; thresholds used for $\kappa$ do not apply directly to AC1.

The 17 disagreements were concentrated among ambiguous names, including `SAS`, `ATLAS`, `map`, `Bisque`, `node2vec`, `MaGe`, `MEDUSA`, `Tracer` and `LEfSe`. Nine decisions changed from yes to no, five from no to yes, and the second annotator returned the only three `unclear` decisions. The second annotator therefore rejected more of the first annotator’s matches than it accepted previously rejected matches. This difference is relevant when interpreting an LLM annotation intended to reproduce expert decisions.

The effect on coverage was assessed by repeating the calculation with the second annotator’s decisions (Step 8):

**Table S5 | Effect of the second annotator on coverage.** The estimates recalculated with the second annotator’s decisions on the 100 shared items, against the annotator of record’s.

| | annotator of record | second annotator | spread |
| --- | --- | --- | --- |
| mention · RSEc | 67.8% | 67.2% | —0.6 |
| mention · bio.tools | 62.9% | 62.6% | —0.3 |
| entity · RSEc | 57.6% | 56.1% | —1.5 |
| entity · bio.tools | 49.1% | 48.0% | —1.1 |

The observed disagreements changed coverage by up to approximately 1.5 percentage points. This measures their effect on the coverage estimates but does not resolve the disagreement or satisfy the protocol’s agreement threshold. The 17 items remain unresolved and are recorded under `disagreements` in `out/adjudicated.json`.

#### 5. Limitations

1. **The corpus ends in October 2021.** Both registries have expanded since then. The publication period should therefore accompany reported coverage estimates.
2. **Non-software terms were identified among unmatched items.** All 97 terms were obtained from the unmatched items (Step 2b). The frequency of non-software among matched items has not been measured and may inflate coverage. This is an unresolved source of bias.
3. **The entity sample favours commonly mentioned software** (Step 3). Entity coverage may therefore be lower, and the difference between mention and entity coverage greater, than reported.
4. **Named-entity recognition may miss software non-randomly.** Software that is not extracted is absent from the frame. Unusual names may be missed more often, potentially increasing the estimated coverage.

5. **The frame includes mentioned software only.** Unpublished software is outside the scope of this analysis.
6. **$\kappa$ was 0.499, below the protocol threshold, and the pre-specified remedy was not applied** (§4.5). AC1 was 0.795, and substituting the second annotator’s decisions changed coverage by up to approximately 1.5 percentage points.
7. **Expert-supplied matches have not been independently audited.** They contribute nine to fourteen percentage points of coverage. Without that tier the increase attributable to aggregation is 2.9 points by mention and 4.7 by entity rather than 4.9 and 8.5 (§4.1). Mappings from components to suites, such as `SIGI-HMM` → IslandViewer, `Sequest HT` → Proteome Discoverer and `PATRIC` → BV-BRC, require particular attention.
8. **Twenty-four of the 407 unmatched items carry no verdict.** Ten were not reviewed and 14 were reviewed without a decision; all are scored as absent (§3, Step 7).
9. **Four sampled draws were scored as misses without an adjudication.** Three mention draws and one entity draw remained name candidates for the RSEc with no decision attributable to it, and are counted as non-matches. They are recorded as `still_undecided` in `out/adjudicated.json`.
10. **No finite-population correction was applied, and none is appropriate.** The entity sample is 33% of its 1,044-entity pool, but that pool is a size-biased sample of the entities in the frame (limitation 3) rather than the population being estimated. The uncorrected Wilson intervals are therefore the right ones; they would be conservative only if the pool itself were the estimand.

#### 6. Supported and unsupported statements

The results support the following statements, subject to the limitations in §5:

- “Among software mentions in life sciences articles published in 2017–2021, just under two thirds were described by bio.tools and roughly seven tenths by the RSEc.”
- “Aggregation across RSEc sources increased coverage compared with bio.tools alone, on both measures: by 4.9 percentage points among mentions and 8.5 among distinct entities, with both arms matched by the same rules. Setting aside the unaudited expert-review tier the increase is 2.9 and 4.7 points, so three to nine points spans the supported range. The increase reflects additional tool descriptions rather than re-indexing of bio.tools records.”
- “Approximately two fifths of distinct software entities in the samples were not matched to any included RSEc source.”
- “Substituting an independent annotator’s decisions on 100 ambiguous items changed coverage by up to approximately 1.5 percentage points.”
- “For 68% of mentions and 59% of entities already described by bio.tools, the RSEc also contained a record for an installable package, container or hosted instance.”

The following statements are not supported:

**Table S6 | Statements the measurement does not support.** Each with the reason it does not follow from what was measured.

| statement | reason it is unsupported |
| --- | --- |
| “bio.tools covers 59% of the software in the literature” | does not distinguish mention coverage from entity coverage |
| “bio.tools covers 59% of life science software” | the denominator is mentioned software, not all software |
| “at least 28.4%”, quoting the unadjudicated floor | the value precedes completion of adjudication and is not a validated lower bound |
| “coverage is 68%” with no date | the corpus ends in October 2021 |

| statement | reason it is unsupported |
| --- | --- |
| “the RSEc holds 68% and bio.tools 59%, so the other sources hold 9%” | the difference measures additional coverage; source counts overlap |
| “aggregation adds 8.4 points by mention” | this was the figure before the two arms were matched by the same rules; the symmetric value is 4.9 (§4.1) |
| “aggregation adds 4.9 points”, quoted without qualification | the figure rests partly on the unaudited expert tier, without which it is 2.9 (§4.1) |
| “the commons gives 68% of tools a working container” | the measure concerns records for several deployment types; containers and builds were not tested |
| “OpenEBench adds nothing” | it adds no identifiers in this analysis; its monitoring metadata were not assessed (§4.4) |

#### 7. Use of large language models

Large language models were used for analysis and language editing. Their roles and, where applicable, stored annotation labels are described below.

**Claude Opus 5 (Anthropic)** was used for three tasks:

- *Implementation.* The model produced the analysis code, matching rules, figure-generation code and initial report under the author’s direction. The author reviewed these outputs.
- *Expert review of unmatched items* (§3, Step 7), together with GLM-4. The stored annotations use the label `LLM-claude` and cover 388 of the 407 unmatched items in `out/not_found.xlsx`.
- *Independent second annotation* (§3, Step 8). The label `LLM-claude-2` identifies the 100 blinded items in `out/adjudication_iaa_llm-claude-2.tsv`. These decisions were used to calculate agreement (§4.5) and the alternative coverage estimates. They did not replace the annotator of record’s decisions.

**GLM-4 (Zhipu AI)** was used for expert review of unmatched items (§3, Step 7). Both models received the same worksheet. Two variants of the briefing exist, differing in whether the reviewer was given a local read-only checkout of the RSEc content repository; the stored record does not say which model received which. The two models’ outputs were merged before scoring and stored under the single label `LLM-claude` in `out/not_found.xlsx`. The individual model contributions cannot be recovered from the stored worksheets.

**ChatGPT (OpenAI)** was used to improve the language of the report, including clarity, sentence structure and consistency of academic style.

**Briefings.** The instructions the models were given for Steps 7 and 8 are in `prompts/`, with a `README.md` mapping each file to the step it served. They are reproduced in French, as used. The briefing for the human adjudication of name hits (§3, Step 6) is `out/ADJUDICATION_GUIDE.md`. Both Step 7 briefings were amended partway through the run, after most of the curation had been returned: the original wording asserted that commercial software is not described in the RSEc, which is false, and the two items rejected on that ground alone were corrected. The amendment could only raise coverage, which is one reason Step 7 is reported as its own evidence tier (§4.2) rather than folded into the identifier estimate.

**Responsibility and limits of model involvement.** The author completed all 157 primary name-match annotations, recorded under the label `HM`. Model annotations did not replace these decisions. Model-supplied identifiers were accepted only if they resolved under the automatic rules in §3, Step 5. Unresolved identifiers were not counted as matches. Expert review is the component that relies on model output without an independent annotation check; its limitations are described in §5 and proposed audit in §9. The author reviewed the analysis code, figures and text and is responsible for the report. No model is an author.

#### 8. Reproduction

Inputs and their provenance are documented in `README.md`. After obtaining the inputs, the analysis can be reproduced with the `make` targets below. Paths on the right are relative to `out/`; `annex` writes the `.tex` and `.pdf` of this note beside the `Makefile`, under its reader-facing name.

```
make venv         # create .venv, install requirements.txt
make analysis     # filter, scope, sample     -> full/result.json
make worksheet    # the two annotation sheets -> adjudication.tsv,
                  #                              not_found.tsv
#   ... annotate; an .xlsx beside the .tsv takes precedence
make adjudicated  # fold decisions back in    -> adjudicated.json
make symmetry     # §4.1 matching check       -> biotools_symmetry.json
make figures      # every figure in this note -> figures/
make report       # the generated number dump -> full/report.pdf
make annex        # this document, typeset    -> the .tex and .pdf
make test         # 59 tests
```

The review of unmatched items adds two steps between `worksheet` and `adjudicated`: `make exclusions` writes the non-software classifications to `fixtures/non_software_adjudicated.tsv`, and `make analysis` applies them. `make all` runs the sequence without `worksheet`. Regenerating the worksheets would replace the annotations with empty templates; the completed annotations cannot be regenerated automatically.

A run is defined by the Dryad corpus version, the RSEc content checkout (commit `cdbd4690`, rather than the v2026.10 release resolved by the concept DOI), the bio.tools API export and `--seed`. Network lookups are cached on disk so that repeat runs can reuse the same responses.

Classification and exclusion decisions are recorded in `fixtures/non_software.tsv`, the generated `fixtures/non_software_adjudicated.tsv`, `fixtures/journal_scope.tsv` and `rsec.py:EXCLUDED_SOURCES`, together with the annotated workbooks, the second annotator’s worksheet and the annotator briefings in `prompts/` and `out/ADJUDICATION_GUIDE.md`. `result.json` records the exclusion files and RSEc sources used in each run. Figure data are read by `make_figures.py` from `out/full/result.json` and `out/adjudicated.json`.

#### 9. Further work

1. **Review matched items for non-software.** Apply the review used for unmatched items to the approximately 200 matched draws per sample (§5, limitation 2). This would assess a potential source of bias in coverage.
2. **Audit a sample of the 85 expert-supplied matches** (34 to 47 draws), particularly mappings from components to suites (§5, limitation 7).
3. **Resolve the 17 annotation disagreements and recalculate agreement**, with a second human annotator rather than a model, which is what the protocol’s threshold assumes (§4.5). The observed differences changed coverage by up to approximately 1.5 percentage points.
4. **Review the 24 unmatched items that carry no verdict** — the ten never reviewed and the 14 reviewed without a decision (§5, limitation 8).
5. **Sample entities from the full deduplicated entity list and then apply journal scoping.** This would address the sampling bias towards commonly mentioned software (§5, limitation 3).
6. **Report coverage by subfield.** The recorded journal classifications can be used to assess

variation that is not represented by the aggregate estimates.
