## Supplementary Note 2 for "A shared metadata commons for federated research software discovery and reuse"

### Supplementary Note 2: FAIR coverage of software properties used in RSEc sources


Supplementary material. Four tables describing the nine metadata sources aggregated by the Research Software Ecosystem: the FAIR4RS principle each property is mapped to (Table S8), the field that stores it in each source (Table S9), the share of records that carry a value for it (Table S10), and the properties for which a single source is the only supplier (Table S11). Two figures summarise the gain from aggregation and its distribution across the sources.


The Research Software Ecosystem (RSEc) aggregates metadata about bioinformatics software from nine independent sources [1]. The metadata are analysed at two levels, the data models of these sources and their contents, in order to measure the improvement in coverage of the FAIR4RS principles [2] obtained by their combination.

#### 1. Scope of the measurement

Three claims are distinguished throughout, the evidence for each differing in kind and in strength.

- **Scope.** Which properties a source *can* express. Determined from the published records, and reported in Table S9.
- **Population.** How often a source holds a value for a property it defines. Counted over every record in the corpus, and reported in Table S10.
- **Aggregation gain.** What the union of one tool’s records carries that its best single source does not. Counted over tools rather than over records, and reported in Table S11 and Figure S8.

The 79 properties in these tables were derived from the nine sources, by inventorying every field each one publishes. The statement that their union covers all 79 is therefore true by construction, and is not a finding. The assertion made here is narrower: that the mapping from fields to properties represents the information the FAIR4RS principles call for. That assertion underpins the analysis and is not itself established by anything measured here. The audit described in §3 can establish that the mapping is internally consistent and that its values are of the type claimed, but not that a property belongs under the principle chosen for it. The point is restated as the first limitation in §6. Every quantitative claim below concerns realised per-tool coverage, which is a measurement.

The FAIR4RS principles are, further, properties of software, whereas the nine sources are systems that describe software. A registry cannot make a tool read standard formats, carry a licence or expose a persistent identifier; it can only support the publication, dissemination and retrieval of that information, which is itself an essential function. The analyses reported here therefore describe the completeness of that information rather than the properties of the software. Four questions may accordingly be asked of a given tool’s licence: whether the tool is licensed; whether the combination of metadata schemas in the RSEc allows the licence to be recorded; whether the licence is in fact recorded there; and whether combining the sources records it more often than any single source does. The last three correspond to the three claims above. The first is a property of the software and is outside the scope of this analysis.

### 2. Data

All figures come from the RSEc metadata commons [1] at commit `cdbd4690`.

**Table S7 | The nine RSEc sources.** What each describes, the files it is read from in the metadata commons, and the number of records read. Record counts are of the source as the commons holds it, not of the population any later table is drawn on.

| Source | What it describes | Read from | Records | Ref. |
|---|---|---|---:|---|
| bio.tools | curated registry of life-science software | `data/<tool>/*.biotools.json` | 34,481 | [3] |
| Bioconda | package recipes for the Conda distribution | `imports/bioconda/*.yaml` | 11,110 | [4] |
| BioContainers | container images built from those recipes | `data/<tool>/*.biocontainers.yaml` | 8,973 | [5] |
| Bioconductor | R packages for bioinformatics | `imports/bioconductor/*.bioconductor.json` | 2,418 | [6] |
| Debian | packages in the Debian distribution | `imports/debian-med/*.debian.yaml` | 1,516 | — |
| Galaxy | tool suites deployed on Galaxy servers | `imports/galaxy/*.galaxy.json` | 1,822 | — |
| BIII | bioimage analysis tools | `data/<tool>/*.neubias.raw.json` | 1,451 | — |
| WorkflowHub | registered computational workflows | `imports/workflowhub/*.workflowhub.json` | 1,586 | — |
| OpenEBench | automated quality assessment of the above | `data/<tool>/*.oeb.metrics.json` | 40,116 | — |

Four sources deposit directly into the tool-centred `data/<tool>/` tree; five stage into `imports/` and are promoted only in part, which is why the aggregation analysis reports more than one population. The Debian column is read from `imports/debian-med/` but is labelled Debian, because its records are not confined to that blend: most carry `blend=debian-med`, while a few dozen come from neurodebian, pkg-r, debian-science, debichem and tryton.

### 3. Methods

**Field inventory.** Every record of every source is flattened to dotted field paths, a list contributing `[]` to the path. For each path we count the records in which it appears and, separately, the records in which it holds a value. Counting records rather than occurrences prevents a single tool with many functions from dominating the figure.

**The property matrix (Table S9).** 79 software properties were derived from those inventories and placed against the 9 sources, 270 of the 711 cells being filled. The tables carry one further row, the `(aggregate)` row under R1, which is not one of the 79 and is excluded from every count, fill rate and figure here; §4 states why it exists. A cell names the field that stores the property in that source, under these conventions:

| notation | meaning |
| --- | --- |
| `–` | the source does not carry the property |
| `(m)` | the source stores a **metric about** the property, not its value. `project.license.osi` is a boolean saying an OSI licence was detected, not the licence. Almost all of OpenEBench is of this kind. |
| `(label)` | the value is a human-readable label where another source stores a resolvable URI |
| `(convention)` | the value is not the thing itself but resolves to it by a documented naming convention. A BioContainers record’s `name` is the container at `quay.io/biocontainers/<name>` |
| `type=X` | the field is a typed list; the cell applies to entries of type X |
| `where k=v` | the field is a list of name/value pairs; the cell applies to entries matching the condition. `k` may hold a list, in which case `v` has to be one of its members |
| `(source)` | an assertion about how the source publishes or retains its records, not a field inside one. Two rows are of this kind — F4 and A2 — and their fill rate is 100% by construction |
| `(aggregate)` | the row is answered by the matrix as a whole rather than by a field. One row is of this kind — R1 — and its value is derived from the other rows: the share of the property set an average record from that source carries. Unlike every other row in Table S10 this is a share of the *properties*, not of the records |

`crosswalk/check_matrix.py` asserts that every field named in the matrix occurs in the data.

**Fill rates (Table S10).** For each cell, the share of that source’s records holding a value in at least one of the fields named. Where a property spans several fields the union is counted. Conditions are evaluated rather than ignored: counting every entry of Debian’s `registries[]` list, instead of only those naming bio.tools, would overstate that cell twofold. A stem such as `Suite_runs_*` matches the family of fields it names, while a plain path matches itself or its children and nothing else, so `about.license` does not count a recipe carrying only `about.license_file`. Booleans count as values: `False` in OpenEBench indicates that the check was performed and returned a negative result.

A string that states explicitly that there is no value — `unknown`, `not available`, `n/a`, `-` — counts as absent, matched against the whole trimmed value so that prose mentioning the word is untouched. Debian’s top-level `license` is populated for every record and says `unknown` for most of them; a record declaring the licence unknown does not record a licence.

**Interpretation of a filled cell.** A cell is filled when the named field holds a value, which is a weaker claim than the row’s name may suggest; two rows are named accordingly. *Homepage or landing page* does not denote the project’s own site: all 1,093 bio.tools records with a `bioconductor-` prefix carry a homepage and all 1,093 point at `bioconductor.org`, as do 38.8% of BioContainers’ `home_url` values, the recipe chain propagating the registry landing page upward. For those same 1,093 packages Bioconductor’s own `URL` is filled 72.7% of the time and names `github.com` in 647 of 795 cases. Both kinds of value satisfy A1, since the software is retrievable from either, but they are not the same object, and aggregation selects the more complete field rather than the more specific one. *Source repository*, under R1.2, is the property that distinguishes them.

*Credited person* likewise asks only that somebody is named. bio.tools types a credit entry with an optional `typeRole`, and the role is mostly absent: 77.3% of records credit a person by name while only 46.2% type any entry at all. Of the records that do, Primary contact accounts for 39.9%, against Developer 8.0%, Maintainer 6.5%, Provider 5.3%, Contributor 3.6%, Support 1.7% and Documentor 1.7%. The row therefore counts named people and leaves the capacity to the Maintainer row, which is the one role with a counterpart in three other sources; an entry typed Maintainer counts under both. The row is not a record of authorship: the typed roles record correspondence more often than contribution.

**Cross-links and their validation.** Fields pointing at another source or at an external scheme were found by pattern and by membership in the target’s identifier set, then *followed in full* rather than sampled. Resolution across 9 source pairs runs from 68.0% (Galaxy -> Bioconda) to 100.0% (bio.tools -> Bioconductor), median 98.0%. Where both records exist, homepage, licence and publication DOI are compared under a normalisation appropriate to each.

**Aggregation (Table S11, Figure S8).** Records are clustered by tool. data/<tool>/ is the RSEc’s own clustering — promotion into it is the step that decides two records describe the same software — extended through the validated cross-links to records staged in `imports/` but never promoted.

Because promotion is partial, a cluster’s membership depends on whether the staged records are counted, and the aggregation figures are therefore reported over three populations. These are used throughout and are not interchangeable.

**co-located** the 4,266 clusters holding records from two or more sources *physically present* in data/<tool>/.

**linked** the 5,708 clusters holding records from two or more sources once the validated cross-links to staged records are followed. Every co-located cluster is also a linked one. **Table S11 and Figure S8 are computed over this population**, as are the headline figures in §5.

**whole corpus** all 43,031 tools the RSEc describes, whatever the number of sources, including the great majority with only one. A claim about the ecosystem as a whole must use this population.

The union of a cluster’s properties is compared against its *best single source*, chosen per cluster as the member covering the most properties there. Selecting the best member per cluster, rather than a single source throughout, sets the comparison against the strongest available alternative. OpenEBench is excluded as a supplier, its fields being metrics about properties rather than values.

**Audit.** Establishing that the matrix names only fields that exist is necessary but not sufficient. The matrix is therefore checked against the data in four directions.

- Every populated field must be claimed by a property, or matched by an exclusion rule carrying a written reason.

- The mapping must be internally consistent. Every cell must compile to a predicate and a value extractor that agree record by record, and any cell naming no field at all must be declared, such a cell being invisible to the other three passes.
- The values a cell selects must satisfy a declared contract for that property. Results are reported as a rate with a Wilson interval and counterexamples, rather than as a verdict. The interval appears here and nowhere else in the note because contract satisfaction is assessed on a sample of each cell’s values; every other quantity reported is a census of the corpus and carries no sampling error.
- Eight type detectors run over every field, claimed or not, and flag any field holding values of a type that no property of that type claims.

The fourth pass is the only one that does not consult the mapping first, and therefore the only one able to identify an omission; it detected five errors during development. 209 cells currently carry a value contract, and 47 populated fields remain neither claimed nor excused. The first pass grades these by how widely they are populated: a field holding a value in at least a fifth of its source’s records is reported as an error, one between a hundredth and a fifth as a warning, and anything rarer is not reported at all. 16 of the 47 fall in the first band and 31 in the second. All are listed in the accompanying audit report as candidates for a row.

#### 4. Mapping of metadata fields to FAIR4RS principles

Table S8 groups the properties by the FAIR4RS principle each serves [2]. The seventeen principles and their wording are the paper’s; the assignment of individual properties to them is ours, because FAIR4RS states principles and does not attribute schema attributes to them one by one. `crosswalk/criteria.py` records every choice another reader could reasonably make differently.

Six placements rest on the paper’s explanatory text rather than on a principle statement alone. They are stated here because they are the points at which another reader would be most likely to diverge.

- **Controlled vocabularies are F2, not an interoperability principle.** F2 asks that the metadata “should follow community standards, and use controlled vocabularies”, so EDAM topic and operation, programming language, operating system and interaction mode are rich metadata. Lamprecht et al. [7] had a dedicated criterion for this; FAIR4RS folds it into F2.
- **Registry cross-links are F3.** F3 is “Metadata clearly and explicitly include the identifier of the software they describe”. A Bioconda recipe carrying `biotools:xyz` is such an identifier, issued by another authority. F4, being searchable and indexable, is a property of the aggregate rather than of a field; the explanatory text has the metadata “harvested by a registry or catalog” [8], which is what the `(source)` row records.
- **I1 is read as describability, not as conformance.** “Software reads, writes and exchanges data in a way that meets domain-relevant community standards” is a property of the software; no metadata system can make it true or false, only record it. The explanatory text states that I1 “ensures that the way that software interacts with other software is clearly described” [8], and names data and metadata types, controlled vocabularies and formats as what does the describing. I1 here therefore asks whether a

source lets the software’s data exchange be described at all, and takes the input and output type and format rows. The vocabulary differs — EDAM URIs in bio.tools, EDAM terms as labels in Debian, Galaxy datatypes in Galaxy — so the rows are not named for EDAM. Galaxy fills the output row only, for the reason given under Limitations.

- **Cost and access restrictions are A1.2, not R1.1.** The two are closely related, both concerning permission, but FAIR4RS separates them by stage rather than by subject. A1.2 governs obtaining the software: its explanation names a licence server having to be contacted, a “requirement for payment before use”, and restrictions by the privilege level of the user [8]. R1.1 governs what may then legally be done with it, and its explanation is entirely about the licence instrument — terms readable by humans and machines, SPDX identifiers, compatibility with the licences of dependencies. bio.tools `cost` and `accessibility` record conditions of access in exactly the paper’s sense and sit at A1.2; the licence rows sit at R1.1. Note that `accessibility` here means open versus restricted access, not accessibility in the sense of usability despite impairment, which FAIR4RS assigns to R3.
- **Screenshot URLs are description rather than access.** A1 is “Software is retrievable by its identifier using a standardized communications protocol”, and every other row under it — source and binary distribution, container image, the hosted instance, the landing page — names somewhere the software itself can be obtained. A screenshot URL does not: following it yields a picture of the software rather than the software. What it supplies is a graphical account of what the tool looks like and does, which is rich metadata, so the row sits under F2 with the other descriptive fields. The value is a URL, but A1 concerns retrieval of the software rather than the form of the value.
- **Dependencies are R2, publications are I2.** R2’s text draws the division explicitly: it “calls for qualified references in software to other software (in aid of reuse). Principle I2 calls for qualified references to anything other than software”. I2’s own text names the other side, saying such references “can also improve the reusability of software by explicitly including references to articles and data sets that document its use”. A publication DOI is a resolvable, qualified reference to a non-software object, so the publication block sits under I2. R1.2 is lineage — “why and how the software came to be, as well as who contributed what, when and where” — which is the credit block plus the source repository: R1.2 takes “a log of changes to source code as it is developed” as the baseline form of provenance and asks for more than it, and the repository link is the pointer to that log. A1 retains the routes by which the software is actually retrieved. R1.2 makes no reference to citation; citation count is an impact metric rather than a reference, and therefore joins the download count under R1.

One principle is answered in the aggregate rather than cell by cell. **R1**, “Software is described with a plurality of accurate and relevant attributes”, is the only one whose text describes the shape of a whole record instead of the presence of a field, and FAIR4RS is explicit about what it means by plurality: where possible, several terms for the same, similar or overlapping concepts should be supplied [8]. That is a description of what aggregating nine independent sources produces. The R1 row therefore carries no field of its own; its cells are annotated `(aggregate)` and its value is the share of the 79 properties that an average record from each source carries, derived from the other rows. That share runs from 14% to 32% across the nine sources taken one at a time, against 46% for the joined record of §5. This comparison is the measurement the row is intended to provide, and the only case in which the note’s principal result constitutes the evidence for a named principle. The download and citation counts remain beneath it as ordinary rows, FAIR4RS allowing relevant attributes to be determined by the repositories and communities that reuse the software.

One principle carries no rows: **A1.1** is a property of the transport protocol, identical across sources, so no per-tool field varies with it.

Two rows are assertions about a source rather than fields of a record, and their cells are marked `(source)`. **F4** asks whether the metadata is searchable and indexable and **A2** whether it survives the software; both are answered by how a source publishes and retains its records, not by anything inside one. The RSEc harvests and re-synchronises all nine, which is the evidence for F4; and no source here deletes a record when the software goes, bio.tools marking it `maturity=Legacy` and the rest keeping it in git history, which is the evidence for A2. Their fill rate is 100% by construction.

**Relation to the earlier grouping.** Until recently this note grouped by Lamprecht et al. [7], the precursor FAIR4RS supersedes and whose relationship to it FAIR4RS tabulates. That choice was made because biotoolsSchema’s own FAIR assessment [9] is written against Lamprecht’s criteria and is the only per-attribute attribution either framework offers; it remains the evidence behind several placements here. The change of framework affected fewer placements than anticipated. The registry cross-links were at Lamprecht’s F4 and are now at FAIR4RS F3, not at I2 as an earlier draft of this note predicted — reading I2 and R2 together shows that I2 is for references to objects that are not software, while the cross-links are identifiers of the software itself. FAIR4RS tabulates its own relationship to Lamprecht, and the correspondences drawn from it here are our reading of that table rather than statements it makes criterion by criterion: Lamprecht’s I2S.1 is absorbed into F2, I2S.2 becomes I1, I4S becomes R2 and R1.3 becomes R3. FAIR4RS’s F1.1 and F1.2 split a distinction Lamprecht’s F1 and F3 only approximated, which is why version identifiers now sit under F1.2 rather than beside release metadata.

#### 5. Results

Over the 5,708 tools of the linked population, a tool’s record carries **36.1** of the 79 properties when the sources are joined, against **26.1** for its best single source and 19.7 for bio.tools alone. The gain is positive under every principle except F4 (Figure S8). F4’s single row is an assertion about the source rather than a field and is satisfied by all nine sources, so joining cannot increase it.

The largest nominal gain is at **R1**, plurality of attributes, at +22.7 points, but this figure should not be taken as the note’s principal result. R1 appears in Figure S8 as its 2 usage-count rows alone, the `(aggregate)` row being excluded, and those two rows are almost perfectly partitioned across sources: download and run counts belong to the package sources, citation counts to bio.tools and OpenEBench. A union over sources must therefore gain on R1, and the margin measures that partition rather than any enrichment of description. It is also a mean over 2 rows where F2’s is a mean over 16.

The largest gain that reflects description rather than partition is F2, at +16.9, where the controlled-vocabulary annotation — EDAM topic and operation above all [10] — is concentrated in bio.tools and BIII and absent from the package sources; a consumer of the package sources obtains it only by joining. The smallest non-zero gain is **A1.2**, access conditions, at

+0.5, followed by I1, where declared input and output types are sparse in every source. The join recovers a property that one source holds and the others lack; it cannot supply a property that is scarce in all of them.

Across the whole corpus of 43,031 tools the same comparison is **24.4** against **23.1**. Both figures are correct; they answer different questions. Only 13% of the tools the RSEc describes reach two or more sources, so for the rest there is nothing to join. A claim about the ecosystem as a whole takes the second number. On the narrower co-located population of 4,266 tools the figure is 36.1 against 26.3.

Of the 36.1 properties in an average joined record, **24.3** come from exactly one source: 67% of the content is held without redundancy, and would be lost with that source.

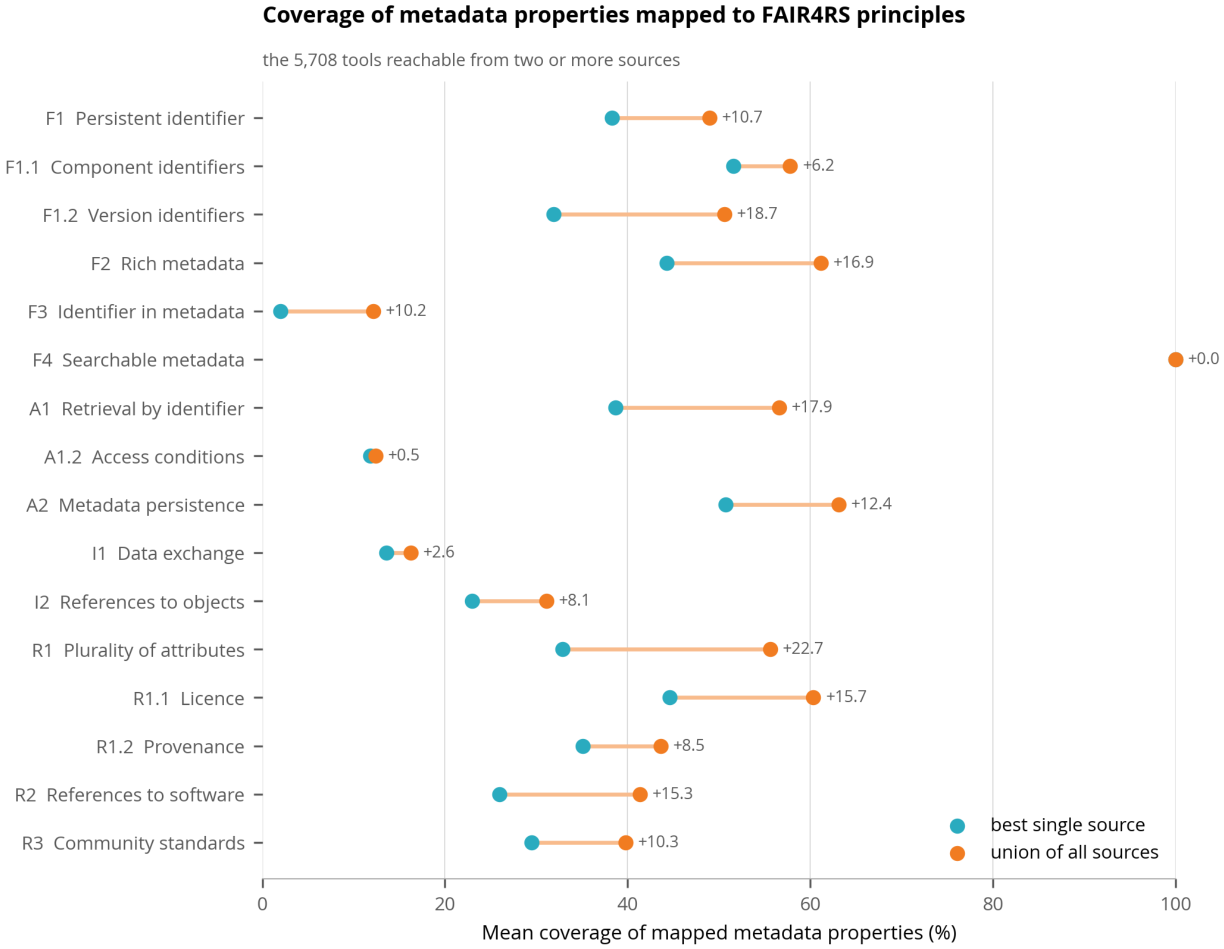


**Figure S8 | Coverage of metadata properties mapped to FAIR4RS principles.** Coverage is measured across 5,708 tools represented in two or more RSEc sources, including records connected through validated cross-references. Metadata properties are mapped to FAIR4RS principles using the crosswalk described in this note. Cyan points represent the best individual source for each tool, selected by the total number of assessed properties present. Orange points represent the union of properties across the tool’s included sources. For each principle, the plotted value is the mean of the per-property coverage percentages across tools. Pale orange lines connect the two values; labels show the increase in percentage points from aggregation. OpenEBench is excluded as a supplier. These measurements describe metadata availability, not software compliance with FAIR4RS.

Figure S9 shows where each source contributes, conditioned on the source having a record for the tool at all. The unconditional view understates every small source, because it does not distinguish the absence of a record from the presence of a record lacking the property. Galaxy’s download-and-run-count row illustrates the difference: it reads 9.4% over all tools and 100% over the tools Galaxy describes. The principle that row belongs to, R1, reads lower than 100% in the figure because Galaxy carries no citation count and the cell is the mean of its two rows.

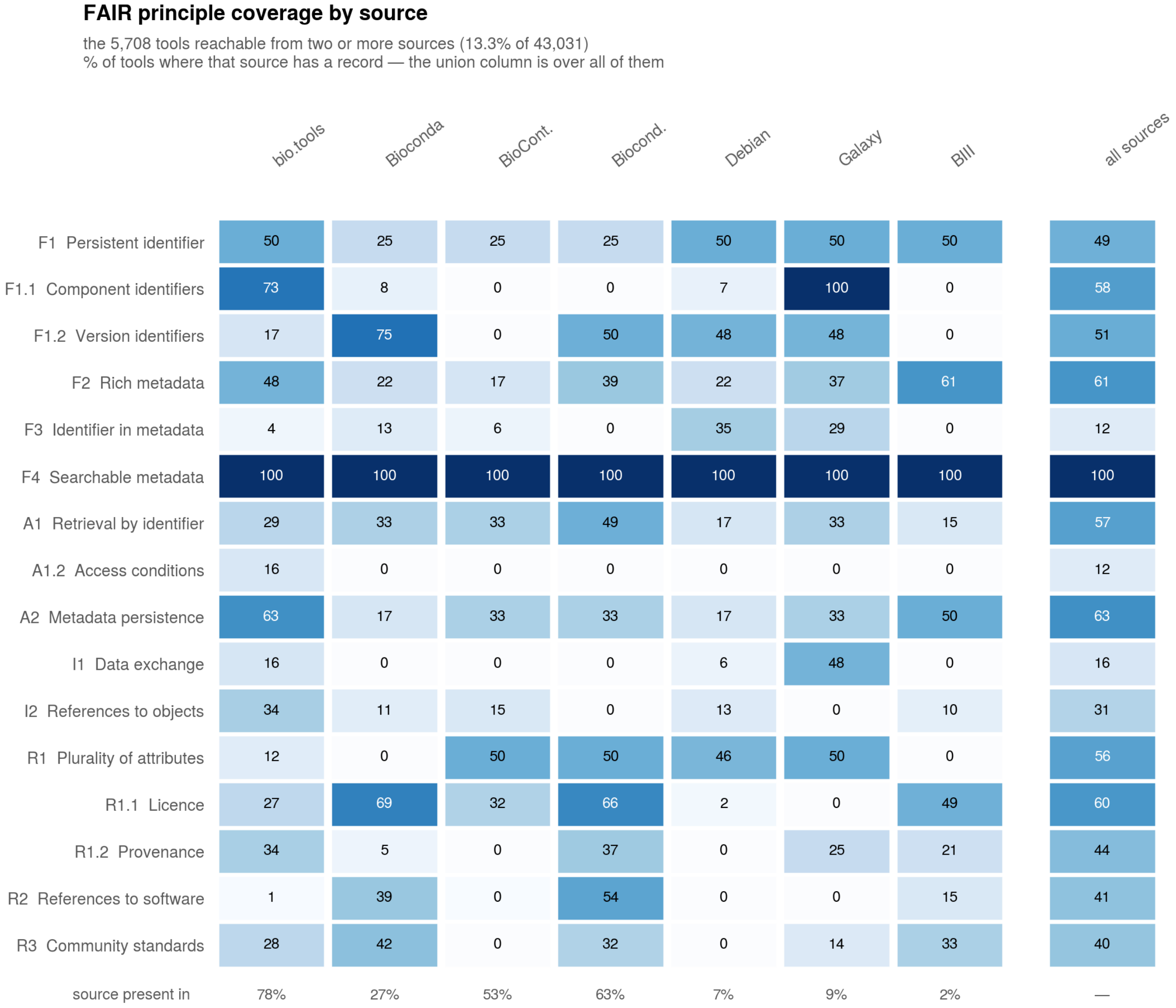

**FAIR principle coverage by source**

the 5,708 tools reachable from two or more sources (13.3% of 43,031)
% of tools where that source has a record — the union column is over all of them

| | bio.tools | Bioconda | BioCont. | Biocond. | Debian | Galaxy | BIII | all sources |
|---|---|---|---|---|---|---|---|---|
| F1 Persistent identifier | 50 | 25 | 25 | 25 | 50 | 50 | 50 | 49 |
| F1.1 Component identifiers | 73 | 8 | 0 | 0 | 7 | 100 | 0 | 58 |
| F1.2 Version identifiers | 17 | 75 | 0 | 50 | 48 | 48 | 0 | 51 |
| F2 Rich metadata | 48 | 22 | 17 | 39 | 22 | 37 | 61 | 61 |
| F3 Identifier in metadata | 4 | 13 | 6 | 0 | 35 | 29 | 0 | 12 |
| F4 Searchable metadata | 100 | 100 | 100 | 100 | 100 | 100 | 100 | 100 |
| A1 Retrieval by identifier | 29 | 33 | 33 | 49 | 17 | 33 | 15 | 57 |
| A1.2 Access conditions | 16 | 0 | 0 | 0 | 0 | 0 | 0 | 12 |
| A2 Metadata persistence | 63 | 17 | 33 | 33 | 17 | 33 | 50 | 63 |
| I1 Data exchange | 16 | 0 | 0 | 0 | 6 | 48 | 0 | 16 |
| I2 References to objects | 34 | 11 | 15 | 0 | 13 | 0 | 10 | 31 |
| R1 Plurality of attributes | 12 | 0 | 50 | 50 | 46 | 50 | 0 | 56 |
| R1.1 Licence | 27 | 69 | 32 | 66 | 2 | 0 | 49 | 60 |
| R1.2 Provenance | 34 | 5 | 0 | 37 | 0 | 25 | 21 | 44 |
| R2 References to software | 1 | 39 | 0 | 54 | 0 | 0 | 15 | 41 |
| R3 Community standards | 28 | 42 | 0 | 32 | 0 | 14 | 33 | 40 |
| source present in | 78% | 27% | 53% | 63% | 7% | 9% | 2% | — |

**Figure S9 | Principle coverage by source.** Each source cell is a percentage of the tools that source describes; the union column is a percentage of all of them. The presence row gives the share of tools each source covers at all. The two denominators differ, so the union column frequently reads below a source column — for 11 of the principles shown, most markedly where F1.1 reads 58 against Galaxy’s 100. This does not contradict Figure S8, where a union cannot fall below its best member, because there both quantities are over the same tools. R1 here, as in Figure S8, is its two usage-count rows only. Seven sources are shown: OpenEBench and WorkflowHub are omitted for the reasons given under Limitations.

Three observations are supported by the three tables together, and by none of them alone.

- **Schema scope is not population.** bio.tools defines the richest schema of the nine and populates much of it, but `version` stands at 23% and `license` at 46%. Table S9 read without Table S10 would overstate both.

- **Population does not imply redundancy.** Across the linked population bio.tools is the sole supplier of the CURIE form for 78% of tools and of tool type for 70%, and Bioconductor the sole supplier of maintainer for 35%. Bioconductor is also the only source whose schema records reverse dependencies at all.
- **Aggregation applies to 13% of the corpus.** 5,708 of 43,031 tools reach two or more sources, and only 4,266 do so without following a cross-link. For the remainder, the aggregate record is the single record.

#### 6. Limitations

- The FAIR principle a property is filed under is our reading, not the paper’s. The audit can establish that the mapping is internally consistent and that values are of the type claimed; it cannot establish that a property belongs under the principle we chose.
- Six of the placements rest on FAIR4RS’s explanatory text rather than on a principle statement, and §4 states the grounds for each; a reader who weighs that text differently would regroup some rows.
- BIII mints `edamontology.org` URIs for terms that are not in EDAM, so only a minority of its EDAM topics resolve to a real identifier. Its apparent interoperability coverage should be read accordingly.
- A quarter of Galaxy’s `Suite_version` values are unexpanded `@TOOL_VERSION@` macros.
- Galaxy fills the output format row but not the input one, which understates it at I1. The asymmetry is in the import rather than in Galaxy: a Galaxy tool wrapper declares the datatype of each input parameter as surely as it declares its outputs, but across all 1,822 records and all 70 distinct fields the snapshot carries `Tool_output_formats` and no input counterpart, so there is no field for the cell to name. Recovering it would mean reading the tool wrappers themselves, which is a different analysis from the one this note performs.
- The homepage and credited-person rows are satisfied by values less specific than their names imply, as §3 sets out. Both are counted against what the field holds, but a reader comparing sources on either row is comparing fields that do not describe the same object.
- Two of the nine sources are absent from Figure S9, which therefore shows seven columns. WorkflowHub is excluded because its cross-links are name-based, so no validated rule attaches its records to a tool; that is a gap in the measurement, not in the source. OpenEBench is excluded because its fields are metrics *about* properties rather than values, so it cannot supply a property to a joined record; for the same reason it is not a supplier in the aggregation of §3 or in Table S11. Both remain in Tables 1 to 3, where scope and fill rate are still meaningful for them.
- 47 populated fields are claimed by no property and excused by no rule. Whether each warrants a row is a judgement the audit does not make.

#### 7. Related work

Sefidbari et al. [11] map 21 metadata resources — ontologies, vocabularies, schemas, Wikidata — onto a reference set of 68 CodeMeta and Schema.org properties, through a community process in which each crosswalk was written by one contributor and reviewed by three; their mappings are openly available [12]. That work is broader than this one and is schema-to-schema, with a typed mapping vocabulary (close, and partial subdivided into broader, narrower and overlapping) that this matrix does not have. This note is narrower and schema-to-data: it measures whether the fields a schema defines hold values, which a crosswalk between specifications cannot establish.

#### 8. Availability and reproducibility

The analysis, its measurement outputs and the source of this document are held in the `annex2/` directory of the paper’s figure repository, at `https://github.com/research-software-ecosystem/rsec-paper-figures`. The corpus they read is the RSEc metadata commons [1], a separate repository, pinned here at commit `cdbd4690`. The cited DOI resolves to the Zenodo deposit of that commons, which is a series of release snapshots rather than the git history; the commit named here is obtained from the repository itself, at `https://research-software-ecosystem.org/git/metadata-commons`, and a snapshot will reproduce these numbers only if it was cut from that commit.

This document and both figures are rebuilt from the committed measurements as follows.

```
git clone https://github.com/research-software-ecosystem/rsec-paper-figures.git
cd rsec-paper-figures/annex2
pip install -r ../requirements.txt
make
```

The pipeline is implemented as a Makefile. `make` builds the document and the figures, `make everything` adds the audit report, and `make help` lists the remaining targets. Typesetting the PDF requires lualatex, pandoc and bibtex, together with the Open Sans and Liberation Mono font families; the figures and the markdown targets build without a TeX installation. `annex2/README.md` states the dependencies in full.

`make measure` re-runs the passes that read the corpus, which takes approximately three quarters of an hour. These require a local checkout of the metadata commons. Its location is taken from the `RSEC_CONTENT` environment variable where that is set, and is otherwise sought at `../metadata-commons` beside the repository and then at `~/content`.

The measurement outputs are tracked alongside the document, so that every number here is citable without rebuilding against a corpus that has since changed. `crosswalk/names.py` holds the deliverable filenames, so that the note number and title are defined once.

The four tables follow, on landscape pages: Table S8 the principle map, Table S9 the field each property occupies in each source, Table S10 the share of records carrying it, and Table S11 the share of multi-source tools for which one source is its only supplier.

**Table S8 | The FAIR4RS principles, and the RSEc properties mapped to each.** The principles and the wording of the *principle* column are Barker et al. (2022), *Introducing the FAIR Principles for research software*, Scientific Data 9, 622, `doi:10.1038/s41597-022-01710-x`, quoted verbatim under its CC BY licence. The explanatory text quoted in section 4 is from the Research Data Alliance document, `doi:10.15497/RDA00068`, also CC BY, which the paper condenses. **The assignment of properties to principles is ours, not theirs:** FAIR4RS states principles and does not attribute schema attributes to them one by one. Four placements rest on that explanatory text rather than on a principle statement — controlled vocabularies under F2, registry cross-links under F3, EDAM input and output under I1, and dependencies under R2 with I2 taking nothing — and `crosswalk/criteria.py` argues each of them from that text, alongside every other choice another reader could reasonably make differently.

| Criterion | Principle (FAIR4RS) | RSEc properties mapped here (ours) |
| --- | --- | --- |
| **F1**<br>Persistent identifier | Software is assigned a globally unique and persistent identifier. | **4** Primary identifier • Namespaced / CURIE form • Upstream source package • URL slug / permalink |
| **F1.1**<br>Component identifiers | Components of the software representing levels of granularity are assigned distinct identifiers. | **1** Components identified below the tool |
| **F1.2**<br>Version identifiers | Different versions of the software are assigned distinct identifiers. | **4** Version • Version of the linked package • Build number • Checksum |
| **F2**<br>Rich metadata | Software is described with rich metadata. | **16** Record class • Display name • Summary / one-line description • Full description • Tool type / category • Screenshot / image • Release channel • Release date • EDAM topic • EDAM operation • Free keywords / tags • Source-specific vocabulary • Collection / community • Programming language • Operating system / platform • Interaction mode |
| **F3**<br>Identifier in metadata | Metadata clearly and explicitly include the identifier of the software they describe. | **9** → bio.tools • → Bioconda • → Bioconductor • → Debian • → Galaxy • → BIII • → WorkflowHub • → RRID (external) • → other registries (external) |
| **F4**<br>Searchable metadata | Metadata are FAIR, searchable and indexable. | **1** Harvestable, searchable metadata |
| **A1**<br>Retrieval by identifier | Software is retrievable by its identifier using a standardised communications protocol. | **6** Homepage or landing page • Source distribution • Binary distribution • Container image • Issue tracker • Hosted / online instance |
| **A1.1**<br>Open protocol | The protocol is open, free, and universally implementable. | *none* — A property of the transport protocol, identical across sources, so no per-tool field varies with it. |
| **A1.2**<br>Access conditions | The protocol allows for an authentication and authorization procedure, where necessary. | **2** Cost • Accessibility / restrictions |
| **A2**<br>Metadata persistence | Metadata are accessible, even when the software is no longer available. | **6** Metadata retained after the software goes • Maturity / status • Curation / validation flag • Website health • Record created • Record last updated |
| **I1**<br>Data exchange | Software reads, writes and exchanges data in a way that meets domain-relevant community standards. | **2** Input data type / format • Output data type / format |
| **I2**<br>References to objects | Software includes qualified references to other objects. | **6** Publication DOI • PMID • PMCID • Publication title • Journal / year • Publication role |
| **R1**<br>Plurality of attributes | Software is described with a plurality of accurate and relevant attributes. | **3** Plurality of descriptions across sources • Citation count • Download / run count |
| **R1.1**<br>Licence | Software is given a clear and accessible license. | **3** Licence • Licence family / openness • Licence file present |
| **R1.2**<br>Provenance | Software is associated with detailed provenance. | **8** Source repository • Credited person • Maintainer • Record curator • Contact email • ORCID • ROR / GRID / FundRef • Attribution instructions |
| **R2**<br>References to software | Software includes qualified references to other software. | **6** Build requirements • Runtime dependencies • Optional dependencies • Reverse dependencies • Relation to other software • Workflow composition |
| **R3**<br>Community standards | Software meets domain-relevant community standards. | **3** Documentation • Usage example • Training material |

**Table S9 | Software properties by source.** Each cell names the field that stores the property in that source. `type=X` restricts the cell to entries of that type in a typed list; `where` gives the condition selecting entries of a name/value list; `(m)` marks a metric *about* the property rather than its value, which is almost all of OpenEBench; `(label)` marks a human-readable label where another source stores a resolvable URI. Grey means the source does not carry the property.

| Property | bio.tools | Bioconda | BioCont. | Biocond. | Debian | Galaxy | BIII | WorkflowHub | OpenEBench |
|---|---|---|---|---|---|---|---|---|---|
| **F1 Persistent identifier** | | | | | | | | | |
| Primary identifier | biotoolsID | package.name | name | Package | package | Suite_ID | nid[].value | id | @id |
| Namespaced / CURIE form | biotoolsCURIE | | | | | | | | @id + @nmsp |
| Upstream source package | | | | | source | | | | |
| URL slug / permalink | | | | | | Suite_parsed_folder | path[].alias | link | |
| **F1.1 Component identifiers** | | | | | | | | | |
| Components identified below the tool | function[] | build.entry_points[], outputs[] | | | descr[].package | Tool_IDs[] | | | |
| **F1.2 Version identifiers** | | | | | | | | | |
| Version | version[] | package.version | | Version | version | Suite_version | | latest_version, versions | |
| Version of the linked package | | | | | | Latest_suite_conda_package_version | | | |
| Build number | | build.number | | | | | | | |
| Checksum | | source.sha256, source.md5, source[].sha256, source[].md5 | | MD5sum | description_md5 | | | content_blobs[].sha1sum, .md5sum | |
| **F2 Rich metadata** | | | | | | | | | |
| Record class | | | | | | | field_type[].target_id | workflow_class | @type |
| Display name | name | package.name | name | Package | package | Suite_ID | title[].value | name | |
| Summary / one-line description | description | about.summary | description | Title | descr[].description | Description | | description | project.summary.description (m) |
| Full description | | about.description | | Description | descr[].long_description | | body[].value | | |
| Tool type / category | toolType[] | | | | | | field_type[] | workflow_class | |
| Screenshot / image | download[].url type=Screenshot | | | | | | field_image[].url | | |
| Release channel | | | | git_branch | release, distribution, component, blend | | | | |
| Release date | | | | Date/Publication, git_last_commit_date | | Suite_first_commit_date | | create_time | |
| EDAM topic | topic[].uri | | | | topics[] (label) | EDAM_topics[] (label) | field_has_topic[].target_uuid | edam_topic[] (label) | |
| EDAM operation | function[].operation[].uri | | | | edam_scopes[].function[] (label) | EDAM_operations[] (label) | field_has_function[].target_uuid | edam_operation[] (label) | |
| Free keywords / tags | | | keywords[] | | tags[].tag | ToolShed_categories[] | field_free_tagging[] | tags[] | |
| Source-specific vocabulary | | | | biocViews[] | | | field_has_biological_terms[], field_supported_image_dimension[] | | |
| Collection / community | collectionID[], elixirNode[], elixirCommunity[] | | | | blend | | | projects[] | |
| Programming language | language[] | | | | | | field_has_programming_language[] | | distribution.sourcecode.interpreted (m) |
| Operating system / platform | operatingSystem[] | extra.additional-platforms[], build.noarch | | OS_type, Archs | | | field_platform[] | | |
| Interaction mode | toolType[] | | | | | | field_has_interaction_level[] | | |
| **F3 Identifier in metadata** | | | | | | | | | |
| → bio.tools | | extra.identifiers[] biotools: | identifiers[] biotools: | | registries[].entry where name=bio.tools | bio.tool_ID | | | @id namespace biotools: |
| → Bioconda | download[].url, link[].url on anaconda.org/bioconda/ | | | | registries[].entry where name=conda:bioconda | Suite_conda_package | | | @id namespace bioconda: |
| → Bioconductor | biotoolsID prefixed bioconductor- | | identifiers[] cran: | | | | | | |
| → Debian | download[].url on tracker.debian.org/pkg/ | extra.identifiers[] debian: | identifiers[] debian: | | | | | | |
| → Galaxy | link[].type=Galaxy service | extra.identifiers[] usegalaxy-eu: | | | | | | | @id namespace galaxy: |
| → BIII | | | | | registries[].entry where name=biii | biii_ID | | | |

| Property | bio.tools | Bioconda | BioCont. | Biocond. | Debian | Galaxy | BIII | WorkflowHub | OpenEBench |
|---|---|---|---|---|---|---|---|---|---|
| → WorkflowHub | | | | | | Related_Workflows[].link | | | |
| → RRID (external) | otherID[].value where otherID[].type=rrid | extra.identifiers[] RRID: | identifiers[] rrid: | | registries[].entry where name=SciCrunch | | | | |
| → other registries (external) | link[].url type=Software catalogue | extra.identifiers[] pypi:, arXiv: | identifiers[] arXiv: | | registries[].entry where name in {OMICtools, guix, PyPI, conda:*} | | | | |
| **F4 Searchable metadata** | | | | | | | | | |
| Harvestable, searchable metadata | (source) REST API and nightly dump | (source) git repository of recipes | (source) registry API and git | (source) BiocViews API and git | (source) UDD and the blends task files | (source) tool-shed exports and git | (source) Drupal JSON API | (source) REST API | (source) REST API |
| **A1 Retrieval by identifier** | | | | | | | | | |
| Homepage or landing page | homepage | about.home | home_url | URL | homepage | Homepage | field_has_location[].uri | link | project.website.operational (m) |
| Source distribution | download[].url type=Source code | source.url, source[].url | | source.ver | | | | | distribution.source_packages (m) |
| Binary distribution | download[].url type=Binaries | | | win.binary.ver, mac.binary.*.ver | | | | | distribution.packages (m) |
| Container image | download[].url type=Container file | | name (convention) | | | | | | |
| Issue tracker | link[].url type=Issue tracker | | | BugReports | | | | discussion_links[].url | support.issue_tracking.public_tracker (m) |
| Hosted / online instance | link[].url type=Galaxy service, type=Service | | | | | Suite_runs_(<server>) | | | |
| **A1.2 Access conditions** | | | | | | | | | |
| Cost | cost | | | | | | | | |
| Accessibility / restrictions | accessibility | | | | | | | | |
| **A2 Metadata persistence** | | | | | | | | | |
| Metadata retained after the software goes | (source) maturity=Legacy; entries are not deleted | (source) retained in git history | (source) retained in git history | (source) deprecated packages keep their record | (source) retained in git history | (source) retained in git history | (source) retained in git history | (source) retained in git history | (source) retained in git history |
| Maturity / status | maturity | | | PackageStatus | | Suite_version_status | | | deprecated |
| Curation / validation flag | validated, confidence_flag | | manually_check | | | | | | |
| Website health | homepage_status | | | | | | | | project.website.ssl, .https, .operational, .redirects[] (m) |
| Record created | additionDate | | | | | | created[].value | create_time | |
| Record last updated | lastUpdate | | | git_last_commit_date | | | changed[].value | update_time | |
| **I1 Data exchange** | | | | | | | | | |
| Input data type / format | function[].input[].data.uri, function[].input[].format[].uri | | | | edam_scopes[].input[].data, edam_scopes[].input[].formats[] (label) | | | | |
| Output data type / format | function[].output[].data.uri, function[].output[].format[].uri | | | | edam_scopes[].output[].data, edam_scopes[].output[].formats[] (label) | Tool_output_formats[] (label) | | | |
| **I2 References to objects** | | | | | | | | | |
| Publication DOI | publication[].doi | extra.identifiers[] doi: | identifiers[] doi: | (citation.html, unparsed) | bib[].value where bib[].key=doi | | field_has_doi[].uri | doi | project.publications[].entries[].doi |
| PMID | publication[].pmid | extra.identifiers[] pmid: | identifiers[] pmid: | | | | | | project.publications[].entries[].pmid |
| PMCID | publication[].pmcid | | | | | | | | project.publications[].entries[].pmcid |
| Publication title | publication[].metadata.title | | | | | | field_has_reference_publication[].title | | project.publications[].entries[].title |
| Journal / year | publication[].metadata.journal, .date | | | | | | | | project.publications[].entries[].year |
| Publication role | publication[].type[] | | | | | | | | |
| **R1 Plurality of attributes** | | | | | | | | | |
| Plurality of descriptions across sources | (aggregate) | (aggregate) | (aggregate) | (aggregate) | (aggregate) | (aggregate) | (aggregate) | (aggregate) | (aggregate) |

| Property | bio.tools | Bioconda | BioCont. | Biocond. | Debian | Galaxy | BIII | WorkflowHub | OpenEBench |
|---|---|---|---|---|---|---|---|---|---|
| Citation count | publication[].metadata.citationCount | | | | | | | | project.publications[].entries[].cit_count |
| Download / run count | | | total_pulls | Rank, dependencyCount | popcon[].insts, .vote | Suite_runs_*, Suite_users_* | | | |
| **R1.1 Licence** | | | | | | | | | |
| Licence | license | about.license | license | License | license, descr[].license | | field_has_license[].value | license | distribution.sourcecode.license (m) |
| Licence family / openness | | about.license_family | | License_is_FOSS, License_restricts_use | | | field_license_openness[] | | project.license.osi, .open_source (m) |
| Licence file present | | about.license_file | | hasLICENSE | | | | | project.website.license (m) |
| **R1.2 Provenance** | | | | | | | | | |
| Source repository | link[].url type=Repository | about.dev_url, source.git_url, source[].git_url | | git_url | | Suite_source | | | distribution.sourcecode.repository.online (m) |
| Credited person | credit[].name | | | Author | | | field_has_author[].value | creators[] | |
| Maintainer | credit[].name where typeRole=Maintainer | extra.recipe-maintainers[] | | Maintainer | | Suite_owner | | | |
| Record curator | owner, editPermission.authors[] | | | | | | field_has_entry_curator[] | | |
| Contact email | credit[].email | | | | | | | | support.email (m) |
| ORCID | credit[].orcidid | | | | | | | | |
| ROR / GRID / FundRef | credit[].rorid, .gridid, .fundrefid | | | | | | | | |
| Attribution instructions | | | | | | | field_attribution_instructions[].value | | |
| **R2 References to software** | | | | | | | | | |
| Build requirements | | requirements.build[], requirements.host[] | | SystemRequirements, NeedsCompilation | | | | | |
| Runtime dependencies | | requirements.run[] | | Depends[], Imports[] | | | field_is_dependent_of[] | | |
| Optional dependencies | | | | Suggests[], Enhances[], LinkingTo[] | | | | | |
| Reverse dependencies | | | | dependsOnMe[], importsMe[], suggestsMe[], linksToMe[] | | | | | |
| Relation to other software | relation[].biotoolsID + relation[].type | extra.parent_recipe.name | anchor_tool | | | | field_is_compatible_with[] | mapped_tools[], tools[] | |
| Workflow composition | | | | | | | field_workflow_steps[] | number_of_steps | |
| **R3 Community standards** | | | | | | | | | |
| Documentation | documentation[].url | about.doc_url | | vignettes[], vignetteTitles[] | | | field_has_documentation[].uri | | project.documentation.general (m) |
| Usage example | | test.commands[] | | | | | field_has_usage_example[].uri | | |
| Training material | | | | | | Related_Tutorials[] | field_is_covered_by_training_mat[] | | project.documentation.training_material (m) |

**Table S10 | Share of each source’s records that carry a value for each property.** Percentage of that source’s records in which at least one of the fields named in Table S9 holds a value. Where a property is spread over several fields the union is counted, so a record carrying any of them counts once. Booleans count as values: `False` in OpenEBench means the check ran and the answer was no.

source has no such field

0% 25% 50% 75% 100%

| Property | bio.tools | Bioconda | BioCont. | Biocond. | Debian | Galaxy | BIII | WorkflowHub | OpenEBench |
|---|---|---|---|---|---|---|---|---|---|
| **F1 Persistent identifier** | | | | | | | | | |
| Primary identifier | 100 | 100 | 100 | 100 | 100 | 100 | 100 | 100 | 100 |
| Namespaced / CURIE form | 100 | | | | | | | | 100 |
| Upstream source package | | | | | 100 | | | | |
| URL slug / permalink | | | | | | 100 | 100 | 100 | |
| **F1.1 Component identifiers** | | | | | | | | | |
| Components identified below the tool | 91 | 12 | | | 15 | 99 | | | |
| **F1.2 Version identifiers** | | | | | | | | | |
| Version | 23 | 100 | | 100 | 100 | 99 | | 100 | |
| Version of the linked package | | | | | | 66 | | | |
| Build number | | 100 | | | | | | | |
| Checksum | | 99 | | 99 | 85 | | | 0.1 | |
| **F2 Rich metadata** | | | | | | | | | |
| Record class | | | | | | | 98 | 100 | 100 |
| Display name | 100 | 100 | 100 | 100 | 100 | 100 | 100 | 100 | |
| Summary / one-line description | 100 | 100 | 100 | 100 | 15 | 99 | | 98 | 99 |
| Full description | | 45 | | 100 | 15 | | 73 | | |
| Tool type / category | 83 | | | | | | 98 | 100 | |
| Screenshot / image | 1.8 | | | | | | 46 | | |
| Release channel | | | | 99 | 100 | | | | |
| Release date | | | | 99 | | 100 | | 100 | |
| EDAM topic | 95 | | | | 2.8 | 31 | 69 | 19 | |
| EDAM operation | 91 | | | | 2.8 | 30 | 78 | 12 | |
| Free keywords / tags | | | 52 | | 19 | 99 | 34 | 70 | |
| Source-specific vocabulary | | | | 100 | | | 72 | | |
| Collection / community | 22 | | | | 100 | | | 0 | |
| Programming language | 66 | | | | | | 46 | | 56 |
| Operating system / platform | 62 | 86 | | 20 | | | 81 | | |
| Interaction mode | 83 | | | | | | 94 | | |
| **F3 Identifier in metadata** | | | | | | | | | |
| → bio.tools | | 17 | 23 | | 28 | 33 | | | 84 |
| → Bioconda | 0.2 | | | | 33 | 88 | | | 29 |
| → Bioconductor | 3.2 | | 0 | | | | | | |
| → Debian | 0 | 0 | 0 | | | | | | |
| → Galaxy | 1.1 | 2.1 | | | | | | | 0.5 |
| → BIII | | | | | 0.4 | 1.1 | | | |
| → WorkflowHub | | | | | | 46 | | | |
| → RRID (external) | 2.1 | 0 | 0 | | 20 | | | | |
| → other registries (external) | 12 | 0 | 0.1 | | 56 | | | | |
| **F4 Searchable metadata** | | | | | | | | | |
| Harvestable, searchable metadata | 100 | 100 | 100 | 100 | 100 | 100 | 100 | 100 | 100 |
| **A1 Retrieval by identifier** | | | | | | | | | |
| Homepage or landing page | 100 | 100 | 97 | 59 | 100 | 86 | 86 | 100 | 99 |
| Source distribution | 13 | 99 | | 99 | | | | | 31 |
| Binary distribution | 1.5 | | | 98 | | | | | 30 |
| Container image | 1.0 | | 100 | | | | | | |

| Property | bio.tools | Bioconda | BioCont. | Biocond. | Debian | Galaxy | BIII | WorkflowHub | OpenEBench |
|---|---|---|---|---|---|---|---|---|---|
| Issue tracker | 6.2 | | | 55 | | | | 37 | 17 |
| Hosted / online instance | 1.8 | | | | | 100 | | | |
| **A1.2 Access conditions** | | | | | | | | | |
| Cost | 32 | | | | | | | | |
| Accessibility / restrictions | 27 | | | | | | | | |
| **A2 Metadata persistence** | | | | | | | | | |
| Metadata retained after the software goes | 100 | 100 | 100 | 100 | 100 | 100 | 100 | 100 | 100 |
| Maturity / status | 14 | | | 1.3 | | 100 | | | 81 |
| Curation / validation flag | 82 | | 100 | | | | | | |
| Website health | 0.7 | | | | | | | | 99 |
| Record created | 100 | | | | | | 100 | 100 | |
| Record last updated | 100 | | | 99 | | | 100 | 100 | |
| **I1 Data exchange** | | | | | | | | | |
| Input data type / format | 12 | | | | 2.6 | | | | |
| Output data type / format | 9.9 | | | | 2.7 | 91 | | | |
| **I2 References to objects** | | | | | | | | | |
| Publication DOI | 89 | 19 | 63 | | 50 | | 4.8 | 33 | 79 |
| PMID | 70 | 0 | 0.1 | | | | | | 67 |
| PMCID | 52 | | | | | | | | 52 |
| Publication title | 54 | | | | | | 25 | | 67 |
| Journal / year | 54 | | | | | | | | 67 |
| Publication role | 22 | | | | | | | | |
| **R1 Plurality of attributes** | | | | | | | | | |
| Plurality of descriptions across sources | 32 | 22 | 14 | 32 | 17 | 25 | 26 | 23 | 23 |
| Citation count | 45 | | | | | | | | 81 |
| Download / run count | | | 100 | 100 | 87 | 100 | | | |
| **R1.1 Licence** | | | | | | | | | |
| Licence | 46 | 99 | 93 | 100 | 15 | | 24 | 100 | 17 |
| Licence family / openness | | 34 | | 0.4 | | | 97 | | 56 |
| Licence file present | | 63 | | 99 | | | | | 99 |
| **R1.2 Provenance** | | | | | | | | | |
| Source repository | 16 | 29 | | 99 | | 98 | | | 18 |
| Credited person | 77 | | | 100 | | | 70 | 63 | |
| Maintainer | 6.5 | 26 | | 100 | | 100 | | | |
| Record curator | 100 | | | | | | 87 | | |
| Contact email | 67 | | | | | | | | 28 |
| ORCID | 24 | | | | | | | | |
| ROR / GRID / FundRef | 0.3 | | | | | | | | |
| Attribution instructions | | | | | | | 2.4 | | |
| **R2 References to software** | | | | | | | | | |
| Build requirements | | 92 | | 99 | | | | | |
| Runtime dependencies | | 92 | | 99 | | | 80 | | |
| Optional dependencies | | | | 92 | | | | | |
| Reverse dependencies | | | | 37 | | | | | |
| Relation to other software | 2.3 | 8.6 | 0.2 | | | | 7.0 | 55 | |
| Workflow composition | | | | | | | 7.6 | 100 | |
| **R3 Community standards** | | | | | | | | | |
| Documentation | 47 | 22 | | 97 | | | 55 | | 25 |
| Usage example | | 89 | | | | | 14 | | |
| Training material | | | | | | 26 | 0.8 | | 1.5 |

**Table S11 | Properties for which a single source is the only supplier.** Of the **5,708** tools of the *linked* population — those reaching two or more sources once the validated cross-links are followed, as §3 defines — the percentage for which *this* source is the only one carrying the property: the coverage that would be lost if it were dropped. Clustering is the RSEc's own, by `data/<tool>/`. OpenEBench is excluded as a supplier, since its fields are metrics about properties rather than values, and is greyed accordingly. A zero means the source carries the property but never alone.

no such field, or not counted

0% 25% 50% 75% 100%

| Property | bio.tools | Bioconda | BioCont. | Biocond. | Debian | Galaxy | BIII | WorkflowHub | OpenEBench |
|---|---|---|---|---|---|---|---|---|---|
| **F1 Persistent identifier** | | | | | | | | | |
| Primary identifier | 1.5 | 0 | 0 | 0 | 0 | 0 | 0 | 0 | |
| Namespaced / CURIE form | 78 | | | | | | | | |
| Upstream source package | | | | | 6.7 | | | | |
| URL slug / permalink | | | | | | 9.2 | 2.0 | 0 | |
| **F1.1 Component identifiers** | | | | | | | | | |
| Components identified below the tool | 47 | 0.2 | | | 0 | 0.6 | | | |
| **F1.2 Version identifiers** | | | | | | | | | |
| Version | 3.5 | 5.9 | | 21 | 1.7 | 2.8 | | 0 | |
| Version of the linked package | | | | | | 8.5 | | | |
| Build number | | 27 | | | | | | | |
| Checksum | | 12 | | 50 | 2.5 | | | 0 | |
| **F2 Rich metadata** | | | | | | | | | |
| Record class | | | | | | | 2.0 | 0 | |
| Display name | 1.5 | 0 | 0 | 0 | 0 | 0 | 0 | 0 | |
| Summary / one-line description | 3.9 | 0.1 | 0.2 | 0 | 0 | 0 | | 0 | |
| Full description | | 2.8 | | 51 | 0.5 | | 1.9 | | |
| Tool type / category | 70 | | | | | | 0.5 | 0 | |
| Screenshot / image | 0.0 | | | | | | 1.6 | | |
| Release channel | | | | 61 | 5.7 | | | | |
| Release date | | | | 62 | | 8.8 | | 0 | |
| EDAM topic | 47 | | | | 0 | 0.1 | 0.2 | 0 | |
| EDAM operation | 47 | | | | 0 | 0.1 | 0.2 | 0 | |
| Free keywords / tags | | | 38 | | 0.3 | 5.0 | 0.6 | 0 | |
| Source-specific vocabulary | | | | 63 | | | 1.7 | | |
| Collection / community | 47 | | | | 3.5 | | | 0 | |
| Programming language | 68 | | | | | | 0.4 | | |
| Operating system / platform | 37 | 3.6 | | 4.7 | | | 0.8 | | |
| Interaction mode | 70 | | | | | | 0.5 | | |
| **F3 Identifier in metadata** | | | | | | | | | |
| → bio.tools | | 16 | 17 | | 1.1 | 4.5 | | | |
| → Bioconda | 0.5 | | | | 2.9 | 7.1 | | | |
| → Bioconductor | 19 | | 0 | | | | | | |
| → Debian | 0.1 | 0.0 | 0 | | | | | | |
| → Galaxy | 0.9 | 3.2 | | | | | | | |
| → BIII | | | | | 0 | 0.1 | | | |
| → WorkflowHub | | | | | | 6.0 | | | |
| → RRID (external) | 1.6 | 0 | 0 | | 3.0 | | | | |
| → other registries (external) | 3.8 | 0 | 0.0 | | 5.3 | | | | |
| **F4 Searchable metadata** | | | | | | | | | |
| Harvestable, searchable metadata | 0 | 0 | 0 | 0 | 0 | 0 | 0 | 0 | |
| **A1 Retrieval by identifier** | | | | | | | | | |
| Homepage or landing page | 9.2 | 0.0 | 12 | 0.1 | 0 | 0 | 0 | 0 | |
| Source distribution | 3.0 | 11 | | 21 | | | | | |
| Binary distribution | 1.0 | | | 62 | | | | | |

| Property | bio.tools | Bioconda | BioCont. | Biocond. | Debian | Galaxy | BIII | WorkflowHub | OpenEBench |
|---|---|---|---|---|---|---|---|---|---|
| Container image | 0.3 | | 53 | | | | | | |
| Issue tracker | 4.2 | | | 28 | | | | 0 | |
| Hosted / online instance | 0.8 | | | | | 8.7 | | | |
| **A1.2 Access conditions** | | | | | | | | | |
| Cost | 15 | | | | | | | | |
| Accessibility / restrictions | 10 | | | | | | | | |
| **A2 Metadata persistence** | | | | | | | | | |
| Metadata retained after the software goes | 0 | 0 | 0 | 0 | 0 | 0 | 0 | 0 | |
| Maturity / status | 8.1 | | | 1.3 | | 6.4 | | | |
| Curation / validation flag | 30 | | 33 | | | | | | |
| Website health | 0.1 | | | | | | | | |
| Record created | 76 | | | | | | 0.2 | 0 | |
| Record last updated | 35 | | | 21 | | | 0.2 | 0 | |
| **I1 Data exchange** | | | | | | | | | |
| Input data type / format | 13 | | | | 0.2 | | | | |
| Output data type / format | 9.6 | | | | 0.2 | 6.6 | | | |
| **I2 References to objects** | | | | | | | | | |
| Publication DOI | 30 | 1.2 | 24 | 0 | 0.1 | | 0.0 | 0 | |
| PMID | 24 | 0 | 0.1 | | | | | | |
| PMCID | 19 | | | | | | | | |
| Publication title | 19 | | | | | | 0.5 | | |
| Journal / year | 19 | | | | | | | | |
| Publication role | 13 | | | | | | | | |
| **R1 Plurality of attributes** | | | | | | | | | |
| Plurality of descriptions across sources | 0 | 0 | 0 | 0 | 0 | 0 | 0 | 0 | |
| Citation count | 18 | | | | | | | | |
| Download / run count | | | 17 | 34 | 0.9 | 3.7 | | | |
| **R1.1 Licence** | | | | | | | | | |
| Licence | 4.2 | 1.2 | 5.9 | 0.5 | 0.1 | | 0.4 | 0 | |
| Licence family / openness | | 8.9 | | 0.3 | | | 2.0 | | |
| Licence file present | | 11 | | 53 | | | | | |
| **R1.2 Provenance** | | | | | | | | | |
| Source repository | 4.2 | 3.8 | | 58 | | 4.1 | | | |
| Credited person | 22 | | | 21 | | | 0.7 | 0 | |
| Maintainer | 0.6 | 2.3 | | 35 | | 7.7 | | | |
| Record curator | 76 | | | | | | 0.1 | | |
| Contact email | 23 | | | | | | | | |
| ORCID | 6.0 | | | | | | | | |
| ROR / GRID / FundRef | 0.1 | | | | | | | | |
| Attribution instructions | | | | | | | 0.1 | | |
| **R2 References to software** | | | | | | | | | |
| Build requirements | | 13 | | 50 | | | | | |
| Runtime dependencies | | 12 | | 50 | | | 1.0 | | |
| Optional dependencies | | | | 56 | | | | | |
| Reverse dependencies | | | | 25 | | | | | |
| Relation to other software | 2.2 | 13 | 0.1 | | | | 0.4 | 0 | |
| Workflow composition | | | | | | | 0.3 | 0 | |
| **R3 Community standards** | | | | | | | | | |
| Documentation | 19 | 2.6 | | 20 | | | 0.5 | | |
| Usage example | | 26 | | | | | 0.7 | | |

| Property | bio.tools | Bioconda | BioCont. | Biocond. | Debian | Galaxy | BIII | WorkflowHub | OpenEBench |
| --- | --- | --- | --- | --- | --- | --- | --- | --- | --- |
| Training material | | | | | | 3.9 | 0.0 | | |
