## Supplementary Note 3 for "A shared metadata commons for federated research software discovery and reuse"

### Supplementary Note 3 - FAIR assessment

Individual FAIR assessment of the *Abyss* bioinformatics software based on the JSON-LD metadata provided through the Bioconda, BioContainers, bio.tools, Debian, Galaxy metadata sources:

- Bioconda: https://github.com/research-software-ecosystem/content/raw/refs/heads/master/data/abyss/abyss.bioconda.jsonld
  - FAIR_assessment-75.00_%25-green
- BioContainers: https://github.com/research-software-ecosystem/content/raw/refs/heads/master/data/abyss/abyss.biocontainers.jsonld
  - FAIR_assessment-75.00_%25-green
- bio.tools: https://github.com/research-software-ecosystem/content/raw/refs/heads/master/data/abyss/abyss.bioschemas.jsonld
  - FAIR_assessment-87.50_%25-green
- Debian: https://github.com/research-software-ecosystem/content/raw/refs/heads/master/data/abyss/abyss.debian.jsonld
  - FAIR_assessment-83.33_%25-green
- Galaxy: https://github.com/research-software-ecosystem/content/raw/refs/heads/master/data/abyss/abyss.galaxy.jsonld
  - FAIR_assessment-66.67_%25-orange

Detailed evaluation of all FAIR sub-principles (0:fail, 1:weak_success, 2:strong_success):

| Metric | Description | bioconda | biocontainers | bio.tools | debian | galaxy |
| --- | --- | --- | --- | --- | --- | --- |
| **F1A** | Unique identifier (reachable URL) | 2 | 2 | 2 | 2 | 2 |
| **F1B** | Persistent identifier | 2 | 2 | 1 | 2 | 2 |
| **F2A** | Structured/discoverability metadata | 1 | 1 | 1 | 1 | 1 |
| **F2B** | Shared vocabularies in metadata | 2 | 2 | 2 | 2 | 2 |
| **A1.1** | Open resolution protocol (HTTP) | 2 | 2 | 2 | 2 | 2 |
| **A1.2** | Access rights / auth procedure | 2 | 2 | 2 | 2 | 0 |
| **I1** | Machine-readable format | 1 | 1 | 1 | 1 | 1 |
| **I2** | Use of shared ontologies | 2 | 2 | 2 | 2 | 2 |

| | | | | | | |
|---|---|---|---|---|---|---|
| **I3** | External links (≥3 URL authorities) | 0 | 0 | 2 | 2 | 2 |
| **R1.1** | Metadata includes license | 2 | 2 | 2 | 2 | 0 |
| **R1.2** | Metadata includes provenance | 0 | 0 | 2 | 0 | 0 |
| **R1.3** | Community standards (ontology registries) | 2 | 2 | 2 | 2 | 2 |
| **Total /24** | | **18** | **18** | **21** | **20** | **16** |
